# Structural Connectivity-Driven Feature Selection Enhances Functional Connectome Fingerprinting Accuracy

**DOI:** 10.64898/2026.12.14.773981

**Authors:** Paula Andrea Triana Guerrero, Xinning Cui, Xiaojing Fang, Marco Bottino, Garvit Joshi, Sina L. Mansour, Henrik Walter, Michael Marxen

## Abstract

Functional connectome fingerprinting identifies individuals based on their unique resting-state functional connectivity (FC) profiles. We investigated how different feature selection strategies and preprocessing options influence fingerprinting accuracy across varying parcellation resolutions. Using 1018 subjects from the Human Connectome Project, we compared a novel structural connectivity (SC)-based selection method with group-averaged FC magnitude-based and random selection. FC matrices were computed for eight different brain parcellations, using Pearson and partial correlation, with and without global signal regression. Our results show that feature selection can increase accuracy above 99% using fewer than 1-2% of the input features. The use of Pearson correlation is recommended as it is robust against even random feature selection. For Pearson correlation, SC-based selection reached higher peak accuracies with fewer connections than the other selectors. Global signal regression improves the results for Pearson correlations and slightly degrades them for partial correlations. While inclusion of subcortical areas reduces performance, a finer parcellation increases it. In conclusion, average SC provides a biologically grounded feature selection tool that can improve fingerprinting performance, outperforms random selection, will reduces computation time and may improve interpretability of relevant features.

**Highlights:**

- Functional brain connectivity matrices can be used to reidentify individuals.
- Feature selection can increase reidentification accuracy substantially.
- Structural connectivity is an effective and biologically grounded feature selector.
- Preprocessing steps can have strong effects on accuracies.

## 1. Introduction

How unique are human brains? As imaging scientists, we may rephrase: how unique are images of a person’s brain? This question is important both for data privacy issues (White et al., 2022), i.e. the potential to reidentify a person on the basis of a brain scan, and for inter-individual differences research, e.g. the investigation of cross-sectional correlations with personality. If two scans of the same person differ more strongly than scans of different people, our ability to explain differences between people on the basis of their brain scans is compromised.

Magnetic resonance imaging (MRI)-based fingerprinting (Finn et al., 2015; Miranda-Dominguez et al., 2014) addresses the related question: how accurately can a person be reidentified in a second scan, usually acquired on a different day, among a larger group of people? Numerous MRI acquisition types and image features may be used for this purpose. The functional connectome, i.e., the correlations of functional MRI time courses between brain regions (functional connectivity, FC), has frequently been used for this purpose. Finn et al., for example, demonstrated a reidentification accuracy of 92.9% in 126 subjects using 268 brain regions and 98% when using a fronto-parietal subset of connections, which are known to show higher inter-subject variability as compared to primary sensory regions (Mueller et al., 2013). These findings were later replicated (Waller et al., 2017), and various research groups have improved upon these results, usually through some kind of data-driven learning procedure (Abbas et al., 2020; Abbas et al., 2021; Amico and Goni, 2018; Cassone et al., 2025; Chiem et al., 2022; Hannum et al., 2023; Li et al., 2021; Ravindra et al., 2021).

When using a complete functional connectome as input features for a reidentification algorithm (and also for other tasks, e.g., prediction of subject characteristics), the number of input features is very large, i.e., for *N* brain regions, 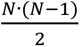 features. This has several disadvantages: i) computation time is often at least linear with the number of features; ii) noise in less important features can reduce accuracy or prediction performance; iii) the interpretation of which features carry the relevant information is challenging because of strong collinearities between features. Thus, feature selection techniques are very useful to alleviate these issues, especially when they are derived on theoretical grounds, not data- or task-dependent and do not reduce accuracy or prediction performance. While data-driven approaches can, by design, achieve higher performance, the resulting feature relevance ranks are often not very reliable due to noise in the data and can only be interpreted post-hoc.

In this paper, we explored two such feature selectors based on a) a group-averaged structural connectome (SC-based) and b) the magnitude of the group-averaged functional connectome (FC-based). We compared the fingerprinting accuracies for different numbers of features (feature selection percentiles [FSPs]) following the ranks defined by these two metrics and investigated the following hypotheses:

H1: Both feature selectors will increase fingerprinting accuracy and outperform random selection. We will identify the performance maxima, the lowest FSP required to reach the peak, and the accuracy attained with all features.

H2: SC-based selection will outperform the FC-based selection based on the assumption that biologically truly existing connections carry more information than connections that may be strongly correlated but are driven by indirect connections.

Additionally, we wanted to explore two methodological hypotheses:

H3: Higher atlas resolution will improve performance. Hannum et al. (2023) showed this only for 200 versus 100 regions. We will expand this using a multi-scale atlas with 128 up to 1024 regions-of-interest (ROIs). We will also investigate the effect of including cortical ROIs only as opposed to using all grey matter ROIs because a number of commonly used brain atlases only provide cortical ROIs. In addition, structural connectivity validity may be reduced when including the cerebellum because it is connected to the cortex only via small fiber tracts that diffusion-weighted imaging (DWI) cannot resolve, and subcortex because grey and white matter are less distinct in this area.

H4: Global signal regression (GSR) will improve performance Hannum et al. (2023). In addition, we also studied the effect of using partial FC versus Pearson FC without specific hypotheses on accuracy but with the hypothesis that partial FC would be more strongly rank-correlated with structure than Pearson FC, which has been well established in the literature (Liegeois et al., 2020; Smith et al., 2013). To demonstrate that both feature selectors outperform random feature selection, we also included results for random selectors.

This study is largely motivated by a fundamental neuroscientific question: To what extent can the high complexity of the functional connectome be reduced by maintaining only structurally supported connections without losing performance (here, fingerprinting accuracy)? The presumption is that the structural connections between different brain regions are largely stable across individuals while functional connections are not to the same degree as different functions and personalities could be implemented on the same axonal structure. In a companion paper to be submitted (Joshi et al.), we are investigating this question with respect to prediction of age, fluid intelligence and alcohol consumption.

## 2. Methods

An overview of the employed analysis workflow is given in Figure 1.

**Figure 1:**
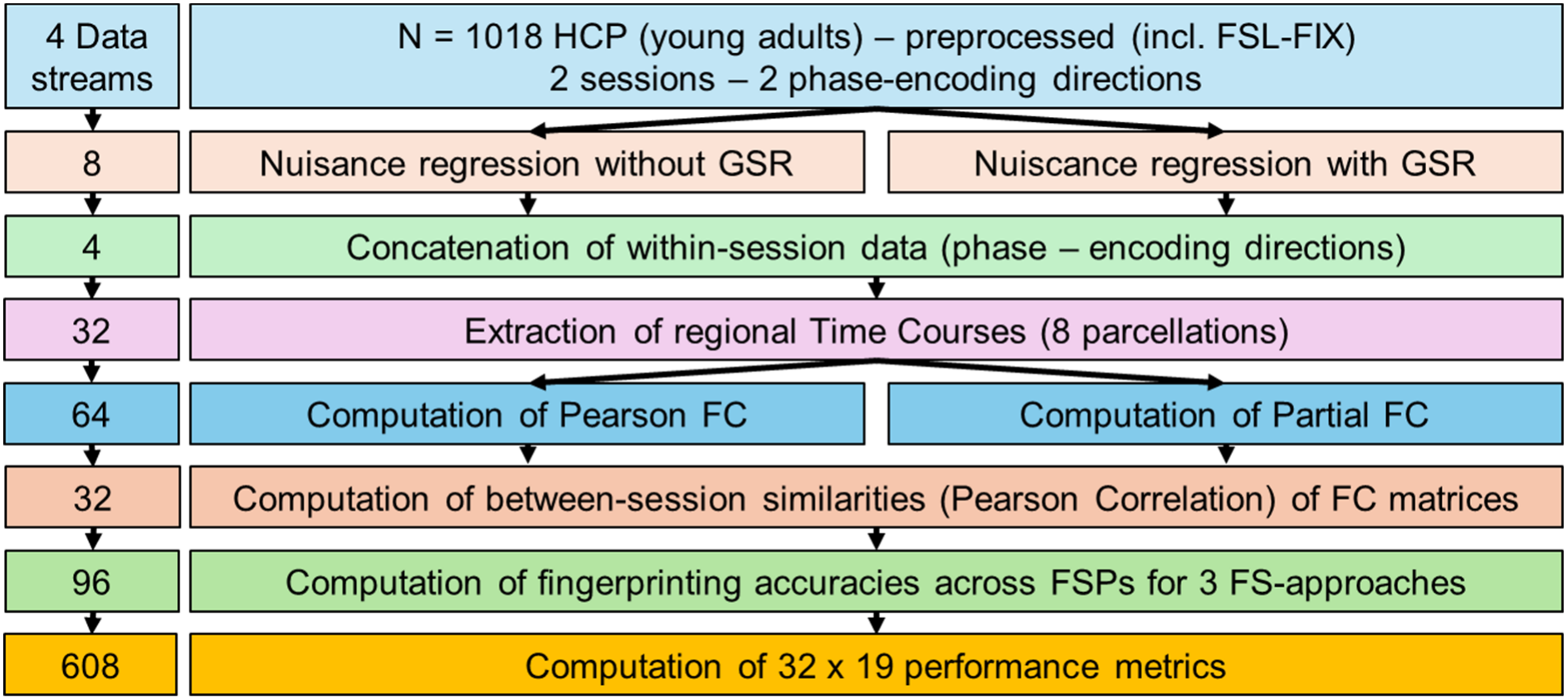
Analysis workflow for the fingerprinting task on the basis of functional connectivity (FC). 96 fingerprinting accuracy curves are evaluated for 3 feature selectors (FS) (SC-based, FC-based, random) and 32 preprocessing data streams (2 nuisance regressions x 8 parcellations x 2 types of correlation). HCP – Human Connectome Project; GSR – global signal regression. In total, 608 performance metrics are generated (see also Table S1 and S2).

### 2.1 Dataset

This study uses data from the HCP S1200 release (Van Essen et al., 2013), which includes high-quality resting-state functional MRI (rs-fMRI) data with a spatial resolution of 2.0 mm × 2.0 mm × 2.0 mm and a repetition time (TR) of 720 ms. Each participant completed two rs-fMRI scanning sessions; in each session, phase encoding directions were alternated between right-to-left and left-to-right, each with an acquisition time of 14 minutes and 24 seconds, for an approximate total of 1 hour of resting-state data over the two days. During the scans, participants were instructed to keep their eyes open and focus on a crosshair displayed on a screen. Both phase encoding directions were used in our analysis. We limited our sample to 1018 healthy young participants (mean ± SD age: 28.9 ± 3.6 years; 534 females) with complete data from both phase encoding directions and sessions.

### 2.2 Functional MRI Preprocessing

The rs-fMRI data were downloaded and preprocessed using the HCP minimal preprocessing pipelines described by Glasser et al. (2013). In brief, preprocessing steps included correction for motion and image distortion, and spatial normalization to the standard Montreal Neurological Institute (MNI) space. Noise components were removed from the data with FSL’s ICA + FIX (Griffanti et al., 2014; Salimi-Khorshidi et al., 2014). We further regressed out six head motion parameters, as well as signals from white matter (WM) and cerebrospinal fluid (CSF). To assess the effect of global signal regression (GSR), this nuisance regression was applied twice, with and without a global signal regressor. All subsequent analyses were performed separately for each pipeline. The global signals were extracted for each subject as the spatial mean over the individual brain masks downloaded from the HCP archive. Afterwards, temporal band-pass filtering (0.01–0.1 Hz) was applied (Leonardi & Van De Ville, 2015). For each participant, data from the two phase-encoding directions within each session were concatenated to create a single connectivity matrix per session for subsequent analysis.

### 2.3 Parcellation

We used the Dictionaries of Functional Modes (DiFuMo) atlas (Dadi et al., 2020) for functional parcellation at four different resolutions: 128, 256, 512, and 1024 regions. As the DiFuMo atlas is provided as a probabilistic map, each voxel was assigned to the region with the highest probability, effectively transforming the probabilistic atlas into a “hard” parcellation of the full brain.

During preliminary analysis, we observed that some atlas-defined regions extended into non-gray matter structures, such as white matter (WM) or cerebrospinal fluid (CSF). Since the goal of our study was to focus on gray matter (GM) signals as the primary source of the blood oxygen level – dependent (BOLD) signal, we implemented a filtering procedure to exclude non-gray matter areas from the parcellation. Specifically, we computed the average GM probability for each region using the GM probability image provided with SPM12 (Ashburner et al., 2021). Regions with an average GM probability value below 25% were assumed to correspond to WM or CSF and were subsequently removed. This procedure resulted in GM atlases for all four parcellations with the number of regions shown in Table 1.

**Table 1:**
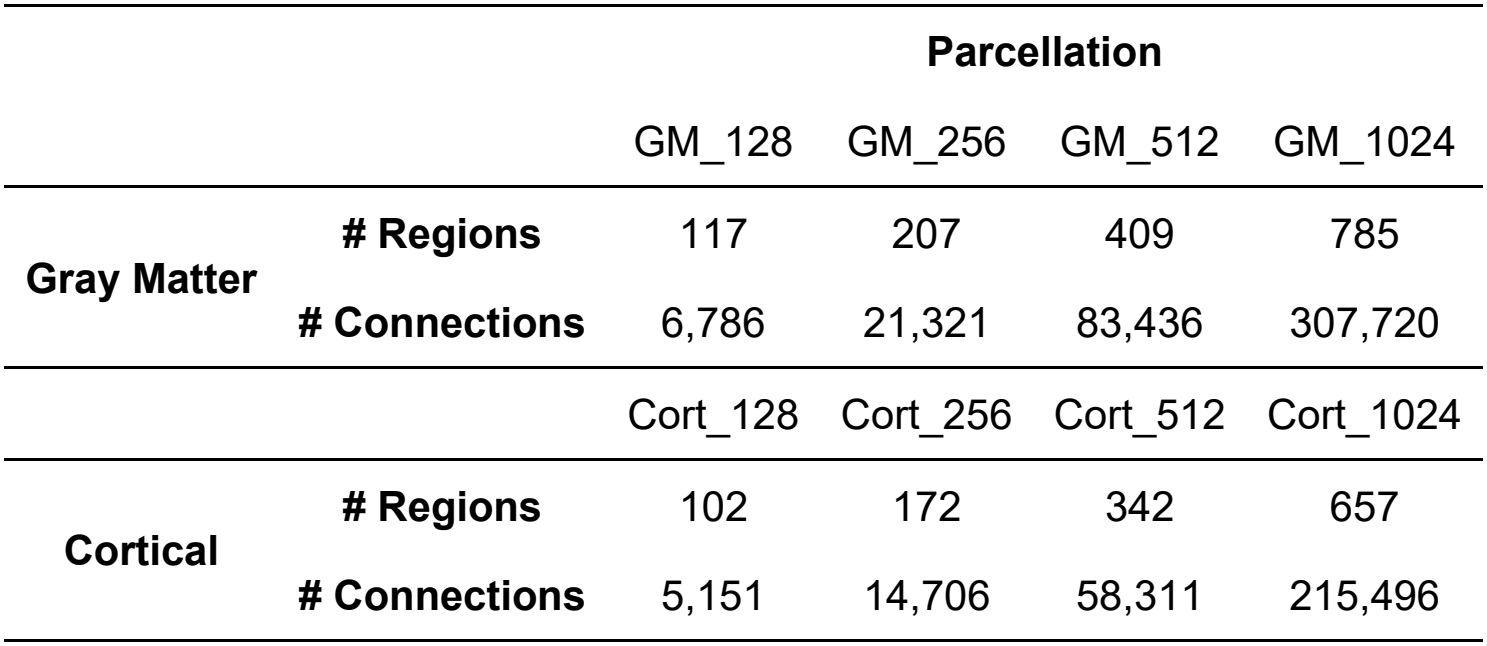
Number of regions for the eight different parcellations, reduced from 128, 256, 512 and 1024 regions, respectively, to gray matter (GM) and cortex as described in the Methods.

|  |  | **Parcellation** |  |  |  |
|  |  | GM_128 | GM_256 | GM_512 | GM_1024 |
|---|---|---|---|---|---|
| **Gray Matter** | **# Regions** | 117 | 207 | 409 | 785 |
|  | **# Connections** | 6,786 | 21,321 | 83,436 | 307,720 |
|  |  | Cort_128 | Cort_256 | Cort_512 | Cort_1024 |
| **Cortical** | **# Regions** | 102 | 172 | 342 | 657 |
|  | **# Connections** | 5,151 | 14,706 | 58,311 | 215,496 |

Additionally, we further refined the above GM parcellation into cortical-only parcellations to study the relevance of cortical versus subcortical/cerebellar brain regions. We used the exclusively cortical Schaefer atlas (Schaefer et al., 2018) in MNI space to define cortical regions within DiFuMo. Any DiFuMo region that did not overlap by at least 20% with the cortical space defined by the Schaefer atlas was discarded for the cortical parcellations. As an additional cleaning step, each region was assigned to one of 19 networks as defined by (Briggs et al., 2018). Using these assignments, regions that were part of the cerebellum (C), basal ganglia network (BGN) and brain stem (BS) networks were discarded for the cortical parcellations. This resulted in eight atlases (parcellations) with the number of regions shown in Table 1.

### 2.4 Functional Connectivity Matrices

Functional connectivity matrices (FCMs) were calculated using both pairwise Pearson’s correlations *r* and partial correlations ρ between the average time courses of each region (Liegeois et al., 2020; Mahadevan et al., 2021). The Fisher Z-transform was applied creating *r*FCMs and ρFCMs, respectively. These symmetric FCMs were computed for both correlation types, each participant (n = 1018), each parcellation, and for both scanning sessions (Day 1 (D1) and Day 2 (D2)). Partial correlations were computed using the ConnectivityMeasure module from Nilearn 0.11.1 with Ledoit-Wolf shrinkage. See, for example, Mahadevan et al. (2021) for a discussion of different FC metrics.

### 2.5 Fingerprinting Procedure

To remove potential temporal sequence (session) effects, the functional connectivity matrices (FCMs) from Day 1 (D1) and Day 2 (D2) were reshuffled into two separate pools, Pool 1 (P1) and Pool 2 (P2). To construct these pools, FCMs from 509 randomly selected subjects from D1 were assigned to P1, and the corresponding FCMs of the same subjects from D2 were assigned to P2. This process was reversed for the remaining 509 subjects: their D1 FCMs were assigned to P2, and their D2 FCMs were assigned to P1. As a result, each pool contained a single FCM from each of the N = 1018 subjects. Only P1 and P2 were used for subsequent fingerprinting analysis.

Only the vector of the upper triangle without the diagonal of the symmetric FCMs (FCV) was kept to optimize computation time. For fingerprinting, the Pearson correlation coefficient was calculated between each FCV in the source pool and all FCVs in the target pool. The FCV with the highest correlation coefficient was selected as the presumably matching FCV. As both P1 and P2 can serve as source or target set, reported accuracies were averaged.

### 2.6 Feature Selectors

Three feature selection methods were evaluated to determine their impact on fingerprinting accuracy and their interaction with thresholding strategies. Each method assigns an importance level to functional features, which is then used to select a subset of features based on a range of thresholds.

#### 2.6.1 FC-based ordering

This order presumes that connections with the strongest FC are most important. Fisher z-values were first averaged across all subjects and both pools. Then, the absolute value of this average was used for the rank order, ensuring that only the strongest FCs regardless of sign were retained. A rank order was computed for each atlas.

#### 2.6.2 SC-based ordering

A group-level voxel-resolution structural connectome (SC) based on HCP diffusion-weighted imaging in the same sample was mapped using an established tractography pipeline detailed elsewhere (Mansour et al., 2023). In short, SC-mapping involved a multi-step process, beginning with probabilistic anatomically constrained tractography (Tournier et al. 2010, Smith et al. 2012) of all participants in the HCP S1200 cohort using MRtrix3 (Tournier et al. 2019). Following this, the obtained tractograms underwent nonlinear transformation into the MNI space, enabling the alignment of individual tractograms in a template space. The endpoints of the streamlines, residing on the white matter-gray matter (WM-GM) boundary, were retained to map a voxel-wise high-resolution connectome. The resulting connectome quantified the number of streamlines linking gray matter voxels in the 2mm MNI space template. Next, a group-level normative connectome was generated by computing the average voxel-wise connectivity strength (average number of streamlines connecting voxel pairs) across all participants. This yielded a quantitative measure of normative adult brain structural connectivity between voxels in MNI space (Mansour et al., 2021, Mansour et al. 2024).

Given an atlas and the SC, the structural connectivity matrix (SCM) for the respective atlas was calculated by summing all streamlines connecting any voxel in region A with any voxel in region B and then dividing by the average number of voxels of the two regions to normalize for region sizes. This process was used to produce one SCM for each of the eight parcellations.

The upper triangle vector of the SCM was used for ranking. As SC was zero for a number of region pairs, accuracies were only computed for FSPs with non-zero connection strength. For higher FSP values, accuracies were set to the 100% FSP value.

#### 2.6.3 Random selection

Average performance was also computed across 10 random selectors, which were orthogonal to the FC-based and the SC-based ranks and each other (Spearman correlation ≈ 0).

### 2.7 Experimental Design Overview and Data Analysis

To evaluate fingerprinting accuracy, we systematically varied several analytical parameters: two preprocessing pipelines (GSR and no-GSR), two correlation types (Pearson and partial), two parcellation types (GM and cortical), four parcellation resolutions (see Table 1), three feature selectors: FC-based, SC-based, and random, and multiple FSP thresholds from 0.1% to 5% in increments of 0.1% and from 5 to 100% in increments of 1%. We computed the following performance metrics: a) fingerprinting accuracy with all features (100% FSP) as a reference and to compare pipelines; b) peak accuracy across FSPs and the associated FSP for all selectors to evaluate the potential of FS; c) the smallest FSP with the same accuracy as obtained with all features to estimate the amount of feature reduction possible without loss in performance; d) accuracy with 1% of all edges to compare the effects of preprocessing options within the same atlas; e) accuracy with 5000 edges to compare preprocessing options and atlases with a constant low number of features covered by all atlases; and f) the smallest FSP to achieve 91% accuracy, which was reached by almost all pipelines to compare pipelines at a given performance level.

## 3. Results

Accuracy when using all features (FSP = 100%), peak accuracy with the associated FSP, the smallest FSP that reaches the same accuracy as using all features, accuracy at FSP = 1% and using 5000 edges, and the smallest FSP to achieve 91% accuracy are listed in Table 2 for both SC- and FC-based selection. Results for the random selection scheme are included in supplementary Tables S1 and S2. In Figure 2, peak accuracies and the corresponding FSPs are shown for Pearson correlation matrices. Accuracies achieved with 5000 selected features are also shown.

**Figure 2:**
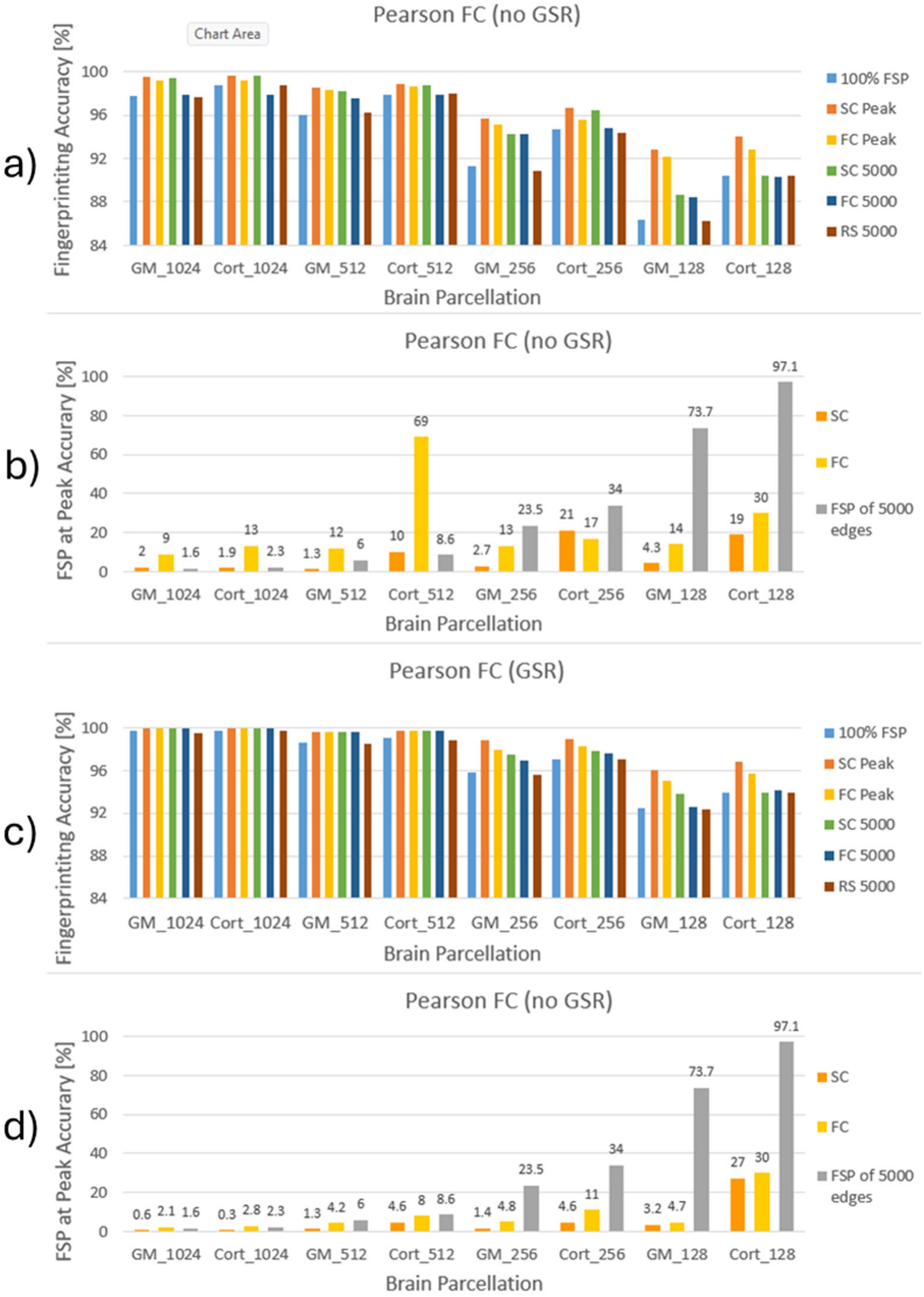
Fingerprinting accuracies (a+c) for all parcellations and Pearson correlation matrices without global signal regression (GSR) (a) and with GSR (<u>c</u>) when using all features (100% FSP), the peak value for structural connectivity-based (SC Peak) and functional connectivity-based (FC Peak) feature selection (FS), and when using 5000 edges with SC-based FS (SC 5000), FC-based FS (FC 5000), and random selection (RS 5000). In b+d), the feature selection percentiles (FSPs) at peak accuracy are given for SC-based selection and FC-based selection. As a reference, the FSP corresponding to 5000 edges is also given, i.e., the percentage of 5000 with respect to all edges of the given parcellation, which allows the viewer to estimate the number of edges that correspond to a given FSP value.

**Table 2:** Fingerprinting accuracy (Acc.) when using all features (feature selection percentile [FSP] = 100%), peak accuracy with the associated FSP, the smallest FSP that reaches the same accuracy as using all features, accuracy at FSP = 1% and using 5000 edges, and the smallest FSP to achieve 91% accuracy are listed for structural connectivity (SC)-based and functional connectivity magnitude (FC)-based feature selection (FS). Results are given when using Pearson correlation and partial correlation to compute FC with and without global signal regression (GSR). When FC was computed using Pearson correlation, FC-based FS was also done using Pearson correlation (magnitude of group average); similarly for partial correlation; i.e. correlation types were not mixed. The similarity measure for fingerprinting between FC matrices was always Pearson correlation.

| **Atlas** | **100% FSP Acc.** | **Maximum Accuracy** |  |  |  | **Smallest FSP equivalent to 100%** |  | **Acc. At 1% of edges** |  | **Acc. With 5000 edges** |  | **Smallest FSP to achieve 91% Acc.** |  |
|  |  | **SC** |  | **FC** |  | **SC** | **FC** | **SC** | **FC** | **SC** | **FC** | **SC** | **FC** |
|  |  | **Acc.** | **FSP** | **Acc.** | **FSP** | **FSP** | **FSP** | **Acc.** | **Acc.** | **Acc.** | **Acc.** | **FSP** | **FSP** |
|---|---|---|---|---|---|---|---|---|---|---|---|---|---|
| **Pearson FC Matrices No GSR** |  |  |  |  |  |  |  |  |  |  |  |  |  |
| GM_1024 | 97.74 | 99.51 | 2 | 99.21 | 9 | 0.1 | 0.3 | 99.21 | 97.94 | 99.41 | 97.94 | 0.1 | 0.1 |
| Cort_1024 | 98.82 | 99.61 | 1.9 | 99.21 | 13 | 0.2 | 4 | 99.31 | 97.74 | 99.61 | 97.94 | 0.1 | 0.1 |
| GM_512 | 96.07 | 98.53 | 1.3 | 98.33 | 12 | 0.3 | 1.4 | 98.43 | 95.78 | 98.23 | 97.54 | 0.2 | 0.3 |
| Cort_512 | 97.94 | 98.92 | 10 | 98.62 | 69 | 0.5 | 8 | 98.43 | 94.99 | 98.72 | 97.94 | 0.2 | 0.5 |
| GM_256 | 91.26 | 95.68 | 2.7 | 95.19 | 13 | 0.6 | 2.5 | 94.11 | 87.33 | 94.30 | 94.30 | 0.6 | 2.2 |
| Cort_256 | 94.70 | 96.66 | 21 | 95.58 | 17 | 1.7 | 15 | 93.32 | 84.68 | 96.46 | 94.79 | 0.7 | 3.4 |
| GM_128 | 86.35 | 92.83 | 4.3 | 92.14 | 14 | 1.3 | 3.3 | 81.83 | 70.04 | 88.61 | 88.41 | 2.1 | 11 |
| Cort_128 | 90.37 | 94.01 | 19 | 92.83 | 30 | 2.1 | 11 | 79.08 | 64.24 | 90.37 | 90.28 | 2.1 | 14 |
| **Pearson FC Matrices GSR** |  |  |  |  |  |  |  |  |  |  |  |  |  |
| GM_1024 | 99.71 | 100 | 0.6 | 100 | 2.1 | 0.1 | 0.5 | 99.90 | 99.80 | 99.90 | 99.90 | 0.1 | 0.1 |
| Cort_1024 | 99.71 | 100 | 0.3 | 100 | 2.8 | 1.9 | 0.6 | 100 | 99.71 | 100 | 99.90 | 0.1 | 0.1 |
| GM_512 | 98.62 | 99.61 | 1.3 | 99.61 | 4.2 | 0.3 | 1.2 | 99.41 | 98.43 | 99.61 | 99.61 | 0.1 | 0.2 |
| Cort_512 | 99.02 | 99.71 | 4.6 | 99.71 | 8 | 0.2 | 1.9 | 99.41 | 97.74 | 99.71 | 99.71 | 0.1 | 0.3 |
| GM_256 | 95.78 | 98.82 | 1.4 | 97.94 | 4.8 | 0.6 | 2 | 97.64 | 91.75 | 97.54 | 96.95 | 0.4 | 0.8 |
| Cort_256 | 97.05 | 98.92 | 4.6 | 98.23 | 11 | 0.4 | 3.6 | 96.76 | 89.98 | 97.84 | 97.64 | 0.5 | 1.1 |
| GM_128 | 92.44 | 96.07 | 3.2 | 95.09 | 4.7 | 1.6 | 2.7 | 86.35 | 79.76 | 93.81 | 92.63 | 1.3 | 1.9 |
| Cort_128 | 93.91 | 96.86 | 27 | 95.68 | 30 | 1.1 | 3.7 | 83.01 | 74.56 | 93.91 | 94.11 | 1.6 | 2.7 |
| **Partial FC Matrices No GSR** |  |  |  |  |  |  |  |  |  |  |  |  |  |
| GM_1024 | 99.61 | 100 | 0.6 | 100 | 0.3 | 0.4 | 0.2 | 99.90 | 100 | 99.80 | 100 | 0.2 | 0.1 |
| Cort_1024 | 99.71 | 100 | 0.5 | 100 | 0.2 | 0.4 | 0.2 | 100 | 100 | 100 | 100 | 0.2 | 0.1 |
| GM_512 | 95.87 | 96.86 | 1.7 | 100 | 1.2 | 1 | 0.4 | 95.87 | 99.80 | 92.24 | 100 | 0.7 | 0.3 |
| Cort_512 | 97.74 | 99.61 | 2 | 100 | 1.4 | 1 | 0.4 | 97.84 | 99.80 | 96.66 | 100 | 0.7 | 0.3 |
| GM_256 | 81.14 | 91.26 | 2.7 | 99.12 | 2.6 | 1.2 | 0.6 | 77.90 | 94.40 | 82.42 | 90.77 | 2.7 | 0.9 |
| Cort_256 | 86.94 | 94.70 | 7 | 99.21 | 3 | 1.7 | 0.9 | 69.55 | 90.18 | 89.78 | 93.52 | 2.1 | 1.2 |
| GM_128 | 98.82 | 99.71 | 10 | 100 | 7 | 3.1 | 2.6 | 67.88 | 86.64 | 98.82 | 99.02 | 1.8 | 1.2 |
| Cort_128 | 99.12 | 100 | 19 | 100 | 7 | 4.9 | 3.6 | 64.05 | 80.35 | 99.12 | 99.21 | 2.1 | 1.5 |
| **Partial FC Matrices GSR** |  |  |  |  |  |  |  |  |  |  |  |  |  |
| GM_1024 | 99.61 | 100 | 0.6 | 100 | 0.3 | 0.3 | 0.1 | 99.90 | 100 | 99.90 | 100 | 0.2 | 0.1 |
| Cort_1024 | 99.90 | 100 | 0.4 | 100 | 0.2 | 0.4 | 0.2 | 100 | 100 | 100 | 100 | 0.2 | 0.1 |
| GM_512 | 95.38 | 97.74 | 1.2 | 100 | 0.9 | 0.8 | 0.3 | 97.35 | 100 | 94.30 | 99.71 | 0.7 | 0.3 |
| Cort_512 | 96.66 | 99.71 | 2.1 | 100 | 0.9 | 0.9 | 0.3 | 98.13 | 100 | 97.35 | 99.80 | 0.6 | 0.2 |
| GM_256 | 77.90 | 91.65 | 2.7 | 98.92 | 2.2 | 1 | 0.5 | 79.67 | 94.79 | 82.61 | 74.26 | 2.5 | 0.9 |
| Cort_256 | 85.76 | 95.28 | 3.9 | 99.31 | 2.8 | 1.6 | 0.9 | 70.53 | 89.78 | 88.51 | 82.22 | 2 | 1.2 |
| GM_128 | 98.33 | 99.41 | 10 | 99.90 | 7 | 3.8 | 2.3 | 64.83 | 84.09 | 98.72 | 98.04 | 1.9 | 1.3 |
| Cort_128 | 98.82 | 99.80 | 17 | 99.90 | 8 | 4.8 | 3.2 | 61.10 | 77.41 | 98.82 | 98.82 | 2.1 | 1.5 |

The following findings with respect to our hypotheses can be reported:

H1 (Both feature selectors will increase accuracy compared to using all features and outperform random selection.): This hypothesis could be confirmed. Figure 3 shows an example of fingerprinting accuracy versus FSP for the GM_512 parcellation. Figure S1 shows equivalent plots for all parcellations. Both SC- and FC-based selection improved the accuracy, in some cases up to 100%, with fewer than 1% of connections. There are, however, important differences between Pearson and partial FC: While accuracy remains nearly constant for ∼5% < FSP < 100% even for random selection in case of Pearson correlation, accuracy drops immediately and substantially for partial FC. Similarly, while both SC- and FC-based FS obtain higher peak accuracies at low FSPs for both Pearson and partial FC, accuracy for partial FC drops substantially for intermediate FSPs except for the noGSR pipeline with FC-based FS. See supplementary Fig. S1 and Tables 2, S1 and S2 for other parcellations.

**Figure 3:**
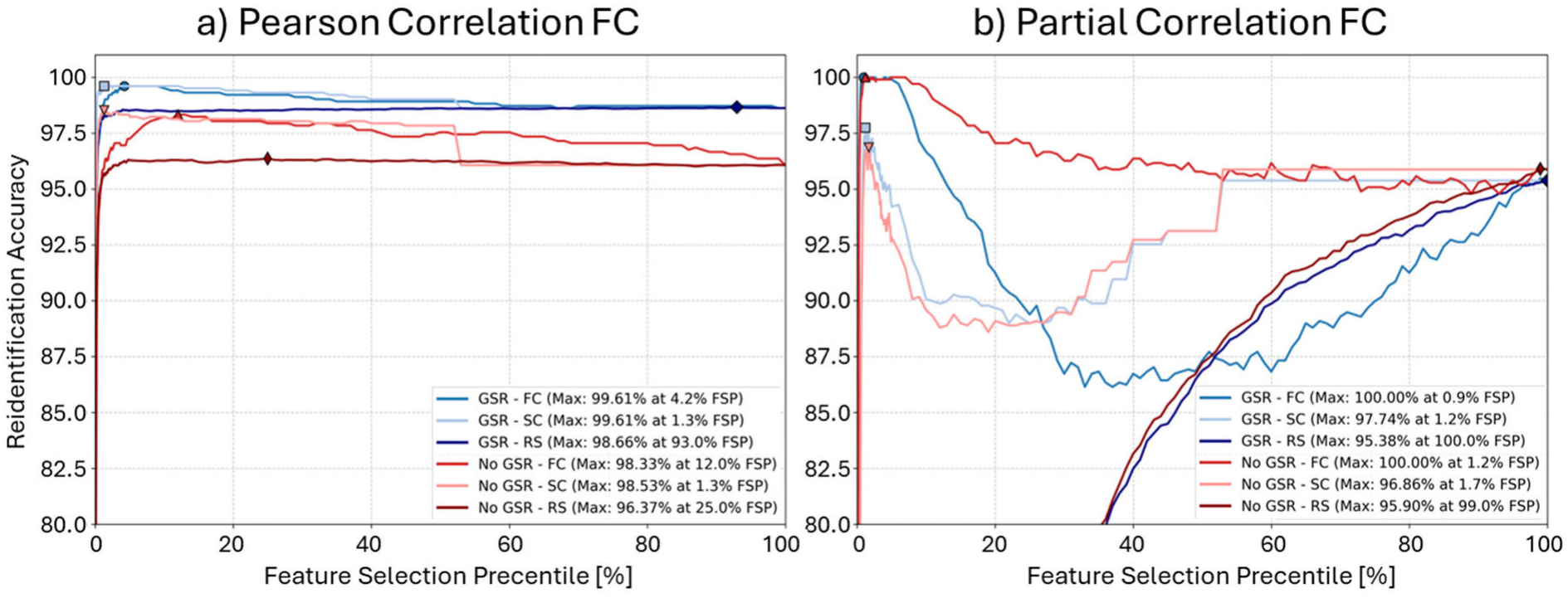
Fingerprinting accuracy versus Feature Selection Percentile (FSP) for the GM_512 parcellation for Pearson correlation FC (a) and partial correlation FC (b). Peak accuracies are marked. Lines are plotted for structural connectivity (SC)-based, functional connectivity magnitude (FC)-based, and random feature selection (RS) for both preprocessing with and without global signal regression (GSR). See Fig. S1 for all parcellations.

H2 (SC-based selection will outperform the FC-based selection):

This hypothesis is largely confirmed for Pearson correlation but not for partial FC, where FC-based selection is superior (see Table 2 and Figure S1). Thus, we summarize the results separately for the two types of FC and report findings across all 16 processing options (8 parcellations with and without GSR). For Pearson FC (see Table 2 and S1): Peak accuracy for SC-based FS is always higher than or as high as FC-based FS. The FSP at the peak is lower for SC-based FS for 15 of 16 pipelines. Accuracy at FSP=1% is always higher for SC-based FS; accuracy with 5000 edges is better in 11 pipelines, the same in 4, and worse in 1 case; FSP at 91% accuracy is always lower or equal (4 pipelines).

For partial FC: Peak accuracy for FC-based FS is always higher than or as high as (5 times at 100%) SC-based FS. The FSP at the peak is always lower for FC-based FS. Accuracy at FSP=1% is always higher or equal (2 times) for FC-based FS; accuracy with 5000 edges is better in 10 pipelines, the same in 3, and worse in 3 cases; FSP at 91% accuracy is always lower.

H3 (Larger atlases will improve performance): This is only partially true (see Table 2 and Figure S1). Actually, opposite to the hypothesis, accuracies with all features are always higher or as high (in 1 case) for cortical parcellations than for the respective full GM parcellations with more ROIs. Similarly, peak accuracies for both SC- and FC-based selection are always higher or as high for cortical parcellations. However, within the GM and cortical parcellations separately, more ROIs improved accuracy (both with all features and peak values) for all pipelines with Pearson FC. For partial FC, there is a peculiarity. Finer parcellations improved accuracies with all features and peak values from 256-parcellations up to 1024 parcellations, but the 128-parcellations performed almost as well as the 1024-parcellations and outperformed (or, for FC-based peaks, matched) the 512-parcellations in both measures; in fact, it reaches near 100% accuracy with only approximately 500 edges.

H4 (Global Signal Regression will improve performance.): Again, results depended on the correlation type (see Table 2 and Figure S1). For Pearson correlation: Accuracy with all features and peak accuracy were always higher with GSR than without, and the FSP at peak accuracy was lower with GSR in 13 of 16 cases (equal in 2, higher in 1). For partial correlation, this pattern was reversed for accuracy with all features, which was lower or equal in 7 of 8 parcellations with GSR than without. Peak accuracies, which occur with the FC-based selection, are very similar with and without GSR: for four parcellations they are at 100% in both cases, with GSR they are lower in 3 cases and higher in one case. FSP values at the peaks are very similar.

We had no clear hypothesis on the effect of the correlation type on accuracies. With GSR, accuracy with all features was higher for Pearson FC than for partial FC in 5 atlases and lower in 3. Without GSR, accuracies were higher in 4 and lower in the other 4 atlases. For peak accuracies across selectors with GSR, values were higher for partial FC in 6 parcellations and at ceiling (100%) for both correlation types in the two finest parcellations (1024); without GSR, values were always higher for partial FC compared to Pearson FC.

We also investigated the rank correlations between selectors with the hypothesis that partial correlations would be more strongly related to structure than Pearson correlation. Results are given in Table S3. The strongest rank correlation with structure among the four functional selectors was observed for partial FC without GSR (ρ = 0.27–0.47, with higher values for cortical and for coarser parcellations). Both FC selectors without GSR are always more strongly correlated with structure than their GSR counterparts. Except for the Cort_128 parcellation, the Pearson FC selector is always more strongly correlated with structure than both GSR approaches. Additionally, correlations with structure are all higher for the cortical parcellations than for the full gray matter parcellations. Lastly, the impact of GSR on ranks was much stronger for Pearson FC than for partial FC.

The overall highest rank correlation between the selectors is 0.71 for the partial FC with and without GSR for the smallest parcellation Cort_128. Generally, this correlation is the highest value in 7 of the 8 parcellations and is on average 0.51. A dependence on the number of ROIs is not obvious. The effect of GSR on Pearson FC is much stronger, i.e. the average rank correlation is only 0.09 between Pearson FC selectors with and without GSR and the correlation with structure is always smallest for Pearson FC with GSR.

For discussion purposes and the interested reader, we included plots of all selector matrices (Figs. S2-8), histograms of test-retest reliability of connectome edges in terms of intra-class correlation (Figs. S9-10), histograms of between-session similarities within- and between-subjects (Figs. S11-12), and histograms of z-values and absolute z-values for all selectors (Figs. S13-16) in the Supplementary Information of this paper.

## 4. Discussion

In this study, we investigated the potential of task-independent feature selection for fMRI resting-state FC-based fingerprinting, specifically the utility of the structural connectome. We considered 32 different processing pipelines varying the brain parcellation, the nuisance regression approach, and the correlation type. In line with our hypothesis (H1), we observed increased accuracies through feature selection for all pipelines (see Table 2 and S1, Figure 2, 3 and S1), in the most extreme case, an increase from 81.14% accuracy to 99.12% for partial FC without GSR and the GM_256 parcellation was observed. Even increases up to 100% accuracy were observed in 12 of 32 pipelines, particularly for partial FC. To our knowledge, such accuracies have rarely been reported for samples of this size, even with data-driven optimization.This is in particular remarkable given that we did not exclude any subjects that may be hard to match, for example due to motion or family relations.

Such high accuracies have several implications. Most importantly, they emphasize that the human functional connectome is highly individual. Given that it is only a compressed derivative of resting-state data, the latter is likely even more distinctive. This has ethical implications (Tovino, 2005) and suggests that not only structural MRI data but also functional MRI data may allow reidentification of an individual among thousands of others, even when data is normalized to a standard space and compressed to FC matrices. Such high accuracies also suggest that within-subject fluctuations in FC between the two scanning sessions are small compared to between-subject differences. This is encouraging for cross-sectional FC studies, but may also indicate that longitudinal studies of FC changes may be more challenging due to fMRI sensitivity issues.

Our data do not yet demonstrate that fMRI data are as identifying as a fingerprint, with an approximate probability of random correspondence of 10^-6^ (Dass et al., 2009), but rather that the available sample size of N=1018 limits the ability to explore this value for fMRI-based fingerprinting (Waller et al., 2017). Note that the smallest measurable drop in accuracy at this N is approximately 0.1%, and that accuracy will decline with sample size. Larger test-retest samples are clearly needed.

Hypothesis H2 that SC-based selection will outperform the FC-based selection was only confirmed for Pearson correlation, with both higher peak accuracies and lower FSP at the peak compared with FC-based selection (see Table 2 and Figure 2). The opposite was observed for partial correlation. Partial correlation with a limited number of regions (∼128) and no GSR is a very attractive pipeline, achieving 99.12% accuracy for the full matrix (Cort_128) and 100% accuracy with fewer than 10% of connections. This is also the pipeline that shows the highest rank correlation with the SC-based selector (see Table S3). This raises the question of how biologically accurate diffusion MRI data reflects axonal structural connectivity (Grisot et al., 2021), especially because we cannot rule out that (partial) FC is, for some regions and preprocessing scenarios, even a better estimator of true structural connectivity than our tractography data. This limits our ability to test our hypothesis that true axonal connections are more informative than indirect connections. We can only conclude that both SC- and FC-based selection at their peaks generally outperform random selection and no selection.

While the above partial FC pipeline with only a few regions seems attractive, most resting state fMRI studies rely on Pearson correlation. Low test-retest reliability (see Fig. S10) and instabilities in fingerprinting performance with the number of regions for partial correlation may explain this. When moving from 102 (Cort_128) to 172 (Cort_256) regions (see Table 1), performance drops massively from 99.12% to 86.94% when using all connections. At the same time, the mean test-retest reliability drops from ICC=0.1 to 0.04, despite 2400 data points used to compute the partial correlation, i.e., far from a regime where the number of time points is on the order of the number of regions. Note that such low ICC values, compared to a mean ICC value between 0.53 and 0.60 for Pearson correlation (see Fig. S9), do not necessarily imply low fingerprinting performance as this depends not directly on the test-retest reliability or the self-similarity of within-subject FC matrices but rather on the ratio of the within-subject to the between-subject similarity (see Figs. S11 and S12 for distributions). On top of the instability of partial correlation with the number of regions, there is an instability with the FSP, which is especially pronounced for the GM_512 parcellation (see Figs. 3 and S1). Here, accuracy drops drastically for intermediate FSP values, indicating that inappropriate FSPs can also increase noise for partial correlation, a phenomenon that does not occur for Pearson correlation. Additionally, random selection leads to a much faster performance drop for partial correlation than for Pearson across all parcellations, which may indicate that information is less redundant across edges for partial correlation. This is also indicated by the much noisier appearance of the partial selector matrices in Figs. S7 and S8 compared to Pearson correlation. Because of these instabilities, we would discourage the use of partial correlation for most FC research. Beyond this data-driven argument, we consider partial correlations conceptually useful only when time courses are sufficiently independent, meaning they differ from all other time courses beyond noise effects. This is usually not the case for atlas-based brain parcellations or for a larger set (∼100) of ICA components.

Hypothesis H3, that larger atlases will improve performance, was confirmed in part: for Pearson correlation, the finer parcellations increase both peak and full matrix performance (see Table 2 and Fig. S1). But also, important observations were made that contradicted this hypothesis: excluding the subcortex and cerebellum improved performance, indicating that these connections contain more noise than a randomly chosen set of connections, because the performance with all connections for cortical parcellations is almost always (14 of 16 pipelines) higher than the peak performance with random selection for the GM atlases (see Tables S1+2). Further research is needed to determine whether this is a consequence of the weaker signal-to-noise ratio (SNR) of multi-band MRI sequences in the subcortex (Srirangarajan et al., 2021) or indeed indicates less individual-specific information in FC of the subcortex/cerebellum. Additionally, contrary to hypothesis H3, partial correlations for the coarsest parcellation outperformed the much finer 256- and 512-parcellations (see above). When comparing performance for Pearson correlation with GSR using only 5000 edges and SC-based selection, using at least the 512-parcellation is recommended, achieving ≥ 99.61% accuracy compared to ≤ 97.84% for the 256-parcellations.

Hypothesis H4, that GSR would improve performance, was confirmed for Pearson correlation but showed a much smaller, opposite effect for partial correlation. The smaller effect for partial correlation could be explained by the fact that partial correlation will account for the global signal to a large degree, even without explicit GSR, because the global signal will be well approximated by a linear combination of the N-2 time courses of the partialled out regions. This is also indicated by the relatively high rank correlation (0.33 - 0.71) between the partial FC-based selector matrices with and without GSR (Table S3) and the fact that z-values are hardly shifted by GSR for partial correlation, while Pearson correlations are shifted drastically by GSR towards more negative values (see Figs. S13-S16). We speculate that GSR removes noise from the data, which could not even be removed by the ICA-based FSL-FIX cleaning of the HCP data. However, the application of GSR remains controversial because it may also introduce non-biological anti-correlations (Saad et al., 2013). In our data, the rank correlation between Pearson selectors with and without GSR is very weak (≤ 0.14) with substantially stronger rank correlation of the noGSR selectors with the SC-based selectors (≥ 0.24) (see Table S3), a drop that is also observed for partial correlations and may indicate that GSR scrambles the relationship between functional and structural connectivity. Future studies should evaluate whether noise reduction techniques other than GSR, such as CompCor (Muschelli et al., 2014), may be as effective in increasing fingerprinting accuracy without affecting the correlation with SC. Despite considering a number of important preprocessing factors that may affect fingerprinting accuracies, additional factors could be considered in future studies; examples are scanning length, different band-pass filters or additional noise reduction techniques. It would also be of interest to study different MRI sequences; the HCP multi-band sequences use a high multi-band factor, which increases SNR heterogeneity (Srirangarajan et al., 2021), and small (2mm isotropic) voxels, which reduce SNR compared to 3mm voxels. Several limitations should be noted. First, peak accuracies and the corresponding FSPs were determined on the same data, which means that they are coupled. Thus, the peak values are optimistic compared to expected values with a preselected FSP in independent data, and the optimal FSPs need validation in independent data. Second, the FC- and SC-based selectors were derived from the same participants, which could bias the results compared to independently generated selectors. Third, we did not test differences between pipelines or selectors statistically; at N = 1018, one participant corresponds to about 0.1% accuracy, so small differences should be interpreted with caution. Finally, all analyses used a single data set with high-quality multi-band acquisitions; generalization to other scanners, protocols and populations remains to be shown.

In summary, we showed in a large sample (N > 1000) that SC-based feature selection increased the peak FC-based fingerprinting accuracy from 95.0% to 97.9% on average over 32 pipelines and, in the most extreme case, from 77.9% to 91.65%, without additional exclusion criteria beyond incomplete data; in 23 of 32 pipelines, the peak was reached with fewer than 5% of the connections. Importantly, the selectors are not optimized for this task but presume that structurally strong connections on the group level carry more identifying information than indirect functional connections. In line with this presumption, we found, for Pearson correlation, that SC-based selection reached higher peak accuracies with fewer connections than the other selectors. Strong structural connections are primarily observed within networks (see Figs. S2, S7, and S8). Such reductions of the human connectome may not only reduce computation time but also alleviate the problem of assigning relevance reliably to highly correlated input features in connectome-based prediction tasks. An obvious follow-up question is how such feature selection will influence performance on prediction tasks, which we are addressing in a companion paper to be submitted in parallel (Joshi, preregistered 2026).

## Acknowledgements

Data was provided by the Human Connectome Project, WU-MinnConsortium (Principal Investigators: David Van Essen and Kamil Ugurbil; 1U54MH091657) funded by the 16 NIH Institutes and Centers that support the NIH Blueprint for Neuroscience Research; and by the McDonnell Center for Systems Neuroscience at Washington University. We gratefully acknowledge the computing time provided to us on the high-performance computers Taurus and Barnard at the NHR Center NHR@TUD (∼2,000 CPUh). This is funded by the Federal Ministry of Education and Research and the state governments participating on the basis of the resolutions of the GWK for the national high-performance computing at universities (www.nhr-verein.de/unsere-partner).

## Author contributions

All the authors have reviewed and approved the final version of the manuscript being submitted and warrant that the article is the authors’ original work, has not been published before and isn’t under consideration for publication elsewhere. Conceptualization: PATG, MM; Methodology: PATG, XC, XF, MB, GJ, SLM, MM; Software: PATG, XC, XF, MB; Formal Analysis: PATG, XC; Investigation: PATG, MB, MM; Data Curation: PATG, XC, XF,GJ, SLM; Writing – Original Draft: PATG, MM; Writing – Review & Editing: PATG, XC, XF, MB, GJ, SLM, HW, MM; Visualization: PATG, XC; Supervision: MM; Project administration: MM; Funding acquisition: MM.

## Ethics Statement

This study used only publicly available data from the Human Connectome Project (HCP), WU-Minn Consortium. We persume all HCP participants gave written informed consent, and data collection was approved by an Ethics Review Board. The data were accessed in accordance with the WU-Minn HCP Open Access Data Use Terms, and no attempt was made to identify or contact any participant. The authors did not collect any new data from human participants. Because the analysis involved only secondary use of publicly available data, no additional ethics approval was applied for.

## Data and code availability

The HCP data are publicly available (Human Connectome Project, 2017). The selector matrices and code will be made available at the time of submission for peer review.

## Declaration on the use of AI

During the preparation of this work, the authors used Claude (Claude Opus 5.5, Anthropic) to improve the language, clarity and readability of the manuscript. After using this tool, the authors reviewed and edited the content as needed and take full responsibility for the content of the publication.

## References

1. Abbas, K., Amico, E., Svaldi, D.O., Tipnis, U., Duong-Tran, D.A., Liu, M., Rajapandian, M., Harezlak, J., Ances, B.M., Goni, J., 2020. GEFF: Graph embedding for functional fingerprinting. Neuroimage 221, 117181.

2. Abbas, K., Liu, M., Venkatesh, M., Amico, E., Kaplan, A.D., Ventresca, M., Pessoa, L., Harezlak, J., Goni, J., 2021. Geodesic Distance on Optimally Regularized Functional Connectomes Uncovers Individual Fingerprints. Brain Connect 11, 333–348.

3. Amico, E., Goni, J., 2018. The quest for identifiability in human functional connectomes. Sci Rep 8, 8254.

4. Ashburner, J., Barnes, G., Chen, C.-C., Daunizeau, J., Flandin, G., Friston, K., Gitelman, D., Glauche, V., Henson, R., Hutton, C., Jafarian, A., Kiebel, S., Kilner, J., Vitvak, V., Mattout, J., Moran, R., Penny, W., Phillips, C., Razi, A., Stephan, K., Tak, S., Tyrer, A., Zeidman, P., 2021. SPM12 Manual. Functional Imaging Laboratory, Wellcome Centre for Human Neuroimaging, UCL Queen Square Institute of Neurology.

5. Briggs, R.G., Conner, A.K., Baker, C.M., Burks, J.D., Glenn, C.A., Sali, G., Battiste, J.D., O’Donoghue, D.L., Sughrue, M.E., 2018. A Connectomic Atlas of the Human Cerebrum-Chapter 18: The Connectional Anatomy of Human Brain Networks. Oper Neurosurg 15, S470–s480.

6. Cassone, B., Saviola, F., Tambalo, S., Amico, E., Hubner, S., Sarubbo, S., Van De Ville, D., Jovicich, J., 2025. TR(Acking) Individuals Down: Exploring the Effect of Temporal Resolution in Resting-State Functional MRI Fingerprinting. Hum Brain Mapp 46, e70125.

7. Chiem, B., Abbas, K., Amico, E., Duong-Tran, D.A., Crevecoeur, F., Goni, J., 2022. Improving Functional Connectome Fingerprinting with Degree-Normalization. Brain Connect 12, 180–192.

8. Dadi, K., Varoquaux, G., Machlouzarides-Shalit, A., Gorgolewski, K.J., Wassermann, D., Thirion, B., Mensch, A., 2020. Fine-grain atlases of functional modes for fMRI analysis. Neuroimage 221, 117126.

9. Dass, S.C., Pankanti, S., Prabhakar, S., Zhu, Y., 2009. Individuality of Fingerprints, In: Li, S.Z., Jain, A. (Eds.), Encyclopedia of Biometrics. Springer US, Boston, MA,pp. 741–751.

10. Finn, E.S., Shen, X., Scheinost, D., Rosenberg, M.D., Huang, J., Chun, M.M., Papademetris, X., Constable, R.T., 2015. Functional connectome fingerprinting: identifying individuals using patterns of brain connectivity. Nat Neurosci 18, 1664–1671.

11. Glasser, M.F., Sotiropoulos, S.N., Wilson, J.A., Coalson, T.S., Fischl, B., Andersson, J.L., Xu, J., Jbabdi, S., Webster, M., Polimeni, J.R., Van Essen, D.C., Jenkinson, M., Consortium, W.U.-M.H., 2013. The minimal preprocessing pipelines for the Human Connectome Project. Neuroimage 80, 105–124.

12. Griffanti, L., Salimi-Khorshidi, G., Beckmann, C.F., Auerbach, E.J., Douaud, G., Sexton, C.E., Zsoldos, E., Ebmeier, K.P., Filippini, N., Mackay, C.E., Moeller, S., Xu, J., Yacoub, E., Baselli, G., Ugurbil, K., Miller, K.L., Smith, S.M., 2014. ICA-based artefact removal and accelerated fMRI acquisition for improved resting state network imaging. Neuroimage 95, 232–247.

13. Grisot, G., Haber, S.N., Yendiki, A., 2021. Diffusion MRI and anatomic tracing in the same brain reveal common failure modes of tractography. Neuroimage 239, 118300.

14. Hannum, A., Lopez, M.A., Blanco, S.A., Betzel, R.F., 2023. High-accuracy machine learning techniques for functional connectome fingerprinting and cognitive state decoding. Hum Brain Mapp 44, 5294–5308.

15. Human Connectome Project, 2017. Young Adults 1200 Subjects Data Release.

16. Joshi, G., Bottino, M., Mansour, S.L., Ehrlich, S., Smolka, M.N., Arold, D., Bernardoni, F., Marxen, M., Structural Connectivity-Driven Feature Selection for Prediction of Phenotypes from the Functional Connectome. OSF preregistration available at https://osf.io/mz9c8/.

17. Joshi, G.X.B., M.; Mansour, S. L.; Smolka, M. N.; Ehrlich, S.; Bernardoni, F.; Arold, D.; Marxen, M., preregistered 2026. The Structural Connectome to Select Functional Connectivity Features for Prediction of Example Phenotypes. OSF preregistration.

18. Li, K., Wisner, K., Atluri, G., 2021. Feature selection framework for functional connectome fingerprinting. Hum Brain Mapp 42, 3717–3732.

19. Liegeois, R., Santos, A., Matta, V., Van De Ville, D., Sayed, A.H., 2020. Revisiting correlation-based functional connectivity and its relationship with structural connectivity. Netw Neurosci 4, 1235–1251.

20. Mahadevan, A.S., Tooley, U.A., Bertolero, M.A., Mackey, A.P., Bassett, D.S., 2021. Evaluating the sensitivity of functional connectivity measures to motion artifact in resting-state fMRI data. Neuroimage 241, 118408.

21. Miranda-Dominguez, O., Mills, B.D., Carpenter, S.D., Grant, K.A., Kroenke, C.D., Nigg, J.T., Fair, D.A., 2014. Connectotyping: model based fingerprinting of the functional connectome. PLoS One 9, e111048.

22. Mueller, S., Wang, D., Fox, M.D., Yeo, B.T., Sepulcre, J., Sabuncu, M.R., Shafee, R., Lu, J., Liu, H., 2013. Individual variability in functional connectivity architecture of the human brain. Neuron 77, 586–595.

23. Muschelli, J., Nebel, M.B., Caffo, B.S., Barber, A.D., Pekar, J.J., Mostofsky, S.H., 2014. Reduction of motion-related artifacts in resting state fMRI using aCompCor. Neuroimage 96, 22–35.

24. Ravindra, V., Drineas, P., Grama, A., 2021. Constructing Compact Signatures for Individual Fingerprinting of Brain Connectomes. Front Neurosci 15, 549322.

25. Saad, Z.S., Reynolds, R.C., Jo, H.J., Gotts, S.J., Chen, G., Martin, A., Cox, R.W., 2013. Correcting brain-wide correlation differences in resting-state FMRI. Brain Connect 3, 339–352.

26. Salimi-Khorshidi, G., Douaud, G., Beckmann, C.F., Glasser, M.F., Griffanti, L., Smith, S.M., 2014. Automatic denoising of functional MRI data: combining independent component analysis and hierarchical fusion of classifiers. Neuroimage 90, 449–468.

27. Schaefer, A., Kong, R., Gordon, E.M., Laumann, T.O., Zuo, X.N., Holmes, A.J., Eickhoff, S.B., Yeo, B.T.T., 2018. Local-Global Parcellation of the Human Cerebral Cortex from Intrinsic Functional Connectivity MRI. Cereb Cortex 28, 3095–3114.

28. Smith, S.M., Vidaurre, D., Beckmann, C.F., Glasser, M.F., Jenkinson, M., Miller, K.L., Nichols, T.E., Robinson, E.C., Salimi-Khorshidi, G., Woolrich, M.W., Barch, D.M., Ugurbil, K., Van Essen, D.C., 2013. Functional connectomics from resting-state fMRI. Trends Cogn Sci 17, 666–682.

29. Srirangarajan, T., Mortazavi, L., Bortolini, T., Moll, J., Knutson, B., 2021. Multi-band FMRI compromises detection of mesolimbic reward responses. Neuroimage 244, 118617.

30. Tovino, S.A., 2005. Currents in contemporary ethics. The confidentiality and privacy implications of functional magnetic resonance imaging. J Law Med Ethics 33, 844–850.

31. Van Essen, D.C., Smith, S.M., Barch, D.M., Behrens, T.E., Yacoub, E., Ugurbil, K., Consortium, W.U.-M.H., 2013. The WU-Minn Human Connectome Project: an overview. Neuroimage 80, 62–79.

32. Waller, L., Walter, H., Kruschwitz, J.D., Reuter, L., Muller, S., Erk, S., Veer, I.M., 2017. Evaluating the replicability, specificity, and generalizability of connectome fingerprints. Neuroimage 158, 371–377.

33. White, T., Blok, E., Calhoun, V.D., 2022. Data sharing and privacy issues in neuroimaging research: Opportunities, obstacles, challenges, and monsters under the bed. Hum Brain Mapp 43, 278–291.

