## Supplement for "Structural Connectivity-Driven Feature Selection Enhances Functional Connectome Fingerprinting Accuracy"

Michael Marxen, Ph.D., Dipl.-Phys.
Section of Systems Neuroscience
Department of Psychiatry and Psychotherapy
Technische Universität Dresden
Würzburger Straße 35
01187 Dresden
Germany
Phone: +49 (351) 46342212
Fax: +49 (351) 46342202
E-Mail: michael.marxen@tu-dresden.de

*Table S1: Fingerprinting results as in Table 2 of the manuscript, including the random selection scheme (RS; average over 10 random selectors), for Pearson FC matrices. NaN: 91% accuracy was not reached.*

| Atlas | 100% FSP Acc. | Maximum Accuracy | | | | | | Smallest FSP equivalent to 100% | | | Acc. At 1% of edges | | | Acc. With 5000 edges | | | Smallest FSP to achieve 91% Acc. | | |
|---|---|---|---|---|---|---|---|---|---|---|---|---|---|---|---|---|---|---|---|
| | | **SC** | | **FC** | | **RS** | | **SC** | **FC** | **RS** | **SC** | **FC** | **RS** | **SC** | **FC** | **RS** | **SC** | **FC** | **RS** |
| | | **Acc.** | **FSP** | **Acc.** | **FSP** | **Acc.** | **FSP** | **FSP** | **FSP** | **FSP** | **Acc.** | **Acc.** | **Acc.** | **Acc.** | **Acc.** | **Acc.** | **FSP** | **FSP** | **FSP** |
| **Pearson FC Matrices No GSR** | | | | | | | | | | | | | | | | | | | |
| GM_1024 | 97.74 | 99.51 | 2 | 99.21 | 9 | 97.89 | 25 | 0.1 | 0.3 | 2.5 | 99.21 | 97.94 | 97.62 | 99.41 | 97.94 | 97.68 | 0.1 | 0.1 | 0.1 |
| Cort_1024 | 98.82 | 99.61 | 1.9 | 99.21 | 13 | 98.87 | 14 | 0.2 | 4 | 3.4 | 99.31 | 97.74 | 98.71 | 99.61 | 97.94 | 98.73 | 0.1 | 0.1 | 0.1 |
| GM_512 | 96.07 | 98.53 | 1.3 | 98.33 | 12 | 96.37 | 25 | 0.3 | 1.4 | 2.8 | 98.43 | 95.78 | 95.43 | 98.23 | 97.54 | 96.27 | 0.2 | 0.3 | 0.3 |
| Cort_512 | 97.94 | 98.92 | 10 | 98.62 | 69 | 98.09 | 13 | 0.5 | 8 | 4.7 | 98.43 | 94.99 | 97.04 | 98.72 | 97.94 | 98.03 | 0.2 | 0.5 | 0.3 |
| GM_256 | 91.26 | 95.68 | 2.7 | 95.19 | 13 | 91.26 | 100 | 0.6 | 2.5 | 100 | 94.11 | 87.33 | 84.10 | 94.30 | 94.30 | 90.84 | 0.6 | 2.2 | 44 |
| Cort_256 | 94.70 | 96.66 | 21 | 95.58 | 17 | 94.70 | 100 | 1.7 | 15 | 100 | 93.32 | 84.68 | 87.27 | 96.46 | 94.79 | 94.35 | 0.7 | 3.4 | 1.9 |
| GM_128 | 86.35 | 92.83 | 4.3 | 92.14 | 14 | 90.46 | 77 | 1.3 | 3.3 | 76 | 81.83 | 70.04 | 64.32 | 88.61 | 88.41 | 86.19 | 2.1 | 11 | NaN |
| Cort_128 | 90.37 | 94.01 | 19 | 92.83 | 30 | 86.35 | 100 | 2.1 | 11 | 100 | 79.08 | 64.24 | 65.04 | 90.37 | 90.28 | 90.40 | 2.1 | 14 | NaN |
| **Pearson FC Matrices GSR** | | | | | | | | | | | | | | | | | | | |
| GM_1024 | 99.71 | 100 | 0.6 | 100 | 2.1 | 99.71 | 83 | 0.1 | 0.5 | 83 | 99.90 | 99.80 | 99.49 | 99.90 | 99.90 | 99.56 | 0.1 | 0.1 | 0.1 |
| Cort_1024 | 99.71 | 100 | 0.3 | 100 | 2.8 | 99.74 | 28 | 1.9 | 0.6 | 2.8 | 100 | 99.71 | 99.65 | 100 | 99.90 | 99.69 | 0.1 | 0.1 | 0.1 |
| GM_512 | 98.62 | 99.61 | 1.3 | 99.61 | 4.2 | 98.66 | 93 | 0.3 | 1.2 | 72 | 99.41 | 98.43 | 98.14 | 99.61 | 99.61 | 98.53 | 0.1 | 0.2 | 0.2 |
| Cort_512 | 99.02 | 99.71 | 4.6 | 99.71 | 8 | 99.02 | 100 | 0.2 | 1.9 | 100 | 99.41 | 97.74 | 98.48 | 99.71 | 99.71 | 98.83 | 0.1 | 0.3 | 0.2 |
| GM_256 | 95.78 | 98.82 | 1.4 | 97.94 | 4.8 | 95.80 | 77 | 0.6 | 2 | 64 | 97.64 | 91.75 | 90.87 | 97.54 | 96.95 | 95.56 | 0.4 | 0.8 | 1.1 |
| Cort_256 | 97.05 | 98.92 | 4.6 | 98.23 | 11 | 97.12 | 46 | 0.4 | 3.6 | 41 | 96.76 | 89.98 | 92.07 | 97.84 | 97.64 | 97.00 | 0.5 | 1.1 | 0.9 |
| GM_128 | 92.44 | 96.07 | 3.2 | 95.09 | 4.7 | 92.45 | 93 | 1.6 | 2.7 | 93 | 86.35 | 79.76 | 75.36 | 93.81 | 92.63 | 92.35 | 1.3 | 1.9 | 8 |
| Cort_128 | 93.91 | 96.86 | 27 | 95.68 | 30 | 93.97 | 94 | 1.1 | 3.7 | 62 | 83.01 | 74.56 | 73.22 | 93.91 | 94.11 | 93.91 | 1.6 | 2.7 | 4.5 |

*Table S2: Fingerprinting results as in Table 2 of the manuscript, including the random selection scheme (RS; average over 10 random selectors), for partial FC matrices. NaN: 91% accuracy was not reached.*

| Atlas | 100% FSP Acc. | Maximum Accuracy | | | | | | Smallest FSP equivalent to 100% | | | Acc. At 1% of edges | | | Acc. With 5000 edges | | | Smallest FSP to achieve 91% Acc. | | |
|---|---|---|---|---|---|---|---|---|---|---|---|---|---|---|---|---|---|---|---|
| | | **SC** | | **FC** | | **RS** | | **SC** | **FC** | **RS** | **SC** | **FC** | **RS** | **SC** | **FC** | **RS** | **SC** | **FC** | **RS** |
| | | **Acc.** | **FSP** | **Acc.** | **FSP** | **Acc.** | **FSP** | **FSP** | **FSP** | **FSP** | **Acc.** | **Acc.** | **Acc.** | **Acc.** | **Acc.** | **Acc.** | **FSP** | **FSP** | **FSP** |
| **Partial FC Matrices No GSR** | | | | | | | | | | | | | | | | | | | |
| GM_1024 | 99.61 | 100 | 0.6 | 100 | 0.3 | 99.65 | 77 | 0.4 | 0.2 | 73 | 99.90 | 100 | 15,29 | 99.80 | 100 | 28.63 | 0.2 | 0.1 | 11 |
| Cort_1024 | 99.71 | 100 | 0.5 | 100 | 0.2 | 99.77 | 78 | 0.4 | 0.2 | 54 | 100 | 100 | 31,11 | 100 | 100 | 64.88 | 0.2 | 0.1 | 7 |
| GM_512 | 95.87 | 96.86 | 1.7 | 100 | 1.2 | 95.90 | 99 | 1 | 0.4 | 99 | 95.87 | 99.80 | 2,55 | 92.24 | 100 | 22.08 | 0.7 | 0.3 | 62 |
| Cort_512 | 97.74 | 99.61 | 2 | 100 | 1.4 | 97.81 | 98 | 1 | 0.4 | 95 | 97.84 | 99.80 | 3,54 | 96.66 | 100 | 48.04 | 0.7 | 0.3 | 42 |
| GM_256 | 81.14 | 91.26 | 2.7 | 99.12 | 2.6 | 81.14 | 100 | 1.2 | 0.6 | 100 | 77.90 | 94.40 | 1,28 | 82.42 | 90.77 | 50.00 | 2.7 | 0.9 | NaN |
| Cort_256 | 86.94 | 94.70 | 7 | 99.21 | 3 | 87.01 | 99 | 1.7 | 0.9 | 99 | 69.55 | 90.18 | 1,57 | 89.78 | 93.52 | 69.88 | 2.1 | 1.2 | NaN |
| GM_128 | 98.82 | 99.71 | 10 | 100 | 7 | 98.82 | 100 | 3.1 | 2.6 | 100 | 67.88 | 86.64 | 2,78 | 98.82 | 99.02 | 97.83 | 1.8 | 1.2 | 31 |
| Cort_128 | 99.12 | 100 | 19 | 100 | 7 | 99.17 | 97 | 4.9 | 3.6 | 85 | 64.05 | 80.35 | 2,58 | 99.12 | 99.21 | 99.17 | 2.1 | 1.5 | 25 |
| **Partial FC Matrices GSR** | | | | | | | | | | | | | | | | | | | |
| GM_1024 | 99.61 | 100 | 0.6 | 100 | 0.3 | 99.66 | 57 | 0.3 | 0.1 | 49 | 99.90 | 100 | 16.99 | 99.90 | 100 | 31.16 | 0.2 | 0.1 | 10 |
| Cort_1024 | 99.90 | 100 | 0.4 | 100 | 0.2 | 99.90 | 100 | 0.4 | 0.2 | 100 | 100 | 100 | 32.45 | 100 | 100 | 66.81 | 0.2 | 0.1 | 6 |
| GM_512 | 95.38 | 97.74 | 1.2 | 100 | 0.9 | 95.38 | 100 | 0.8 | 0.3 | 100 | 97.35 | 100 | 2.77 | 94.30 | 99.71 | 22.85 | 0.7 | 0.3 | 66 |
| Cort_512 | 96.66 | 99.71 | 2.1 | 100 | 0.9 | 97.08 | 94 | 0.9 | 0.3 | 83 | 98.13 | 100 | 3.66 | 97.35 | 99.80 | 48.02 | 0.6 | 0.2 | 44 |
| GM_256 | 77.90 | 91.65 | 2.7 | 98.92 | 2.2 | 77.90 | 100 | 1 | 0.5 | 100 | 79.67 | 94.79 | 1.38 | 82.61 | 74.26 | 47.78 | 2.5 | 0.9 | NaN |
| Cort_256 | 85.76 | 95.28 | 3.9 | 99.31 | 2.8 | 85.76 | 100 | 1.6 | 0.9 | 100 | 70.53 | 89.78 | 1.46 | 88.51 | 82.22 | 66.31 | 2 | 1.2 | NaN |
| GM_128 | 98.33 | 99.41 | 10 | 99.90 | 7 | 98.33 | 100 | 3.8 | 2.3 | 100 | 64.83 | 84.09 | 2.29 | 98.72 | 98.04 | 97.24 | 1.9 | 1.3 | 35 |
| Cort_128 | 98.82 | 99.80 | 17 | 99.90 | 8 | 98.89 | 95 | 4.8 | 3.2 | 89 | 61.10 | 77.41 | 2.30 | 98.82 | 98.82 | 98.89 | 2.1 | 1.5 | 28 |

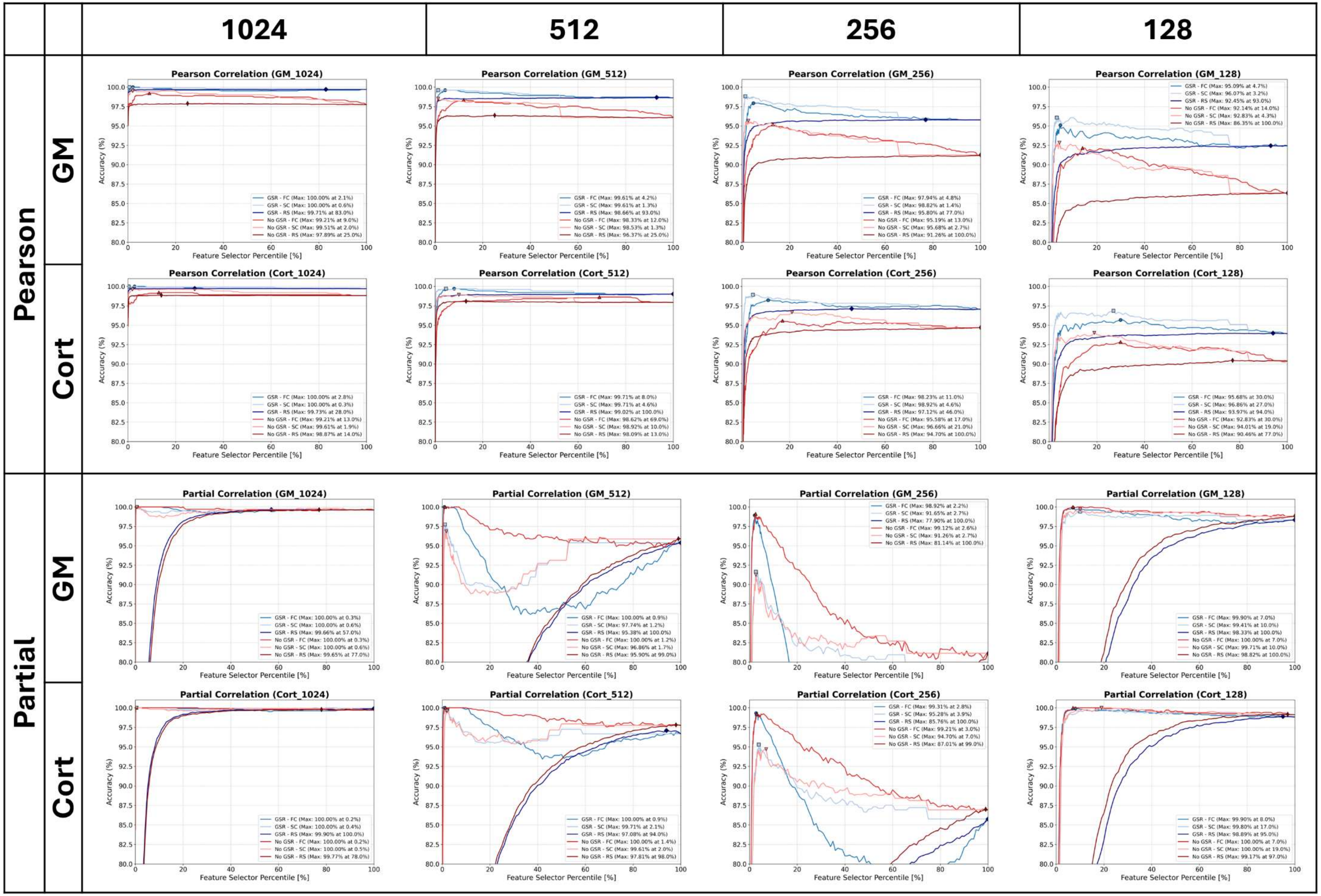


*Figure S1: Fingerprinting accuracy versus feature selection percentile (FSP) for all parcellations, equivalent to Fig. 3 of the manuscript.*

*Table S3: Spearman rank correlations between all feature selectors. The matrices are symmetric.*

| Spearman Correlations between Feature Selectors | | | | | | | | | | |
|---|---|---|---|---|---|---|---|---|---|---|
| | SC | Pearson FC | Partial FC | Pearson FC (GSR) | Partial FC (GSR) | SC | Pearson FC | Partial FC | Pearson FC (GSR) | Partial FC (GSR) |
| | GM_1024 | | | | | Cort_1024 | | | | |
| Structural | 1.00 | 0.24 | 0.27 | 0.14 | 0.15 | 1.00 | 0.27 | 0.36 | 0.22 | 0.23 |
| Pearson FC | 0.24 | 1.00 | 0.34 | 0.12 | 0.15 | 0.27 | 1.00 | 0.38 | 0.14 | 0.21 |
| Partial FC | 0.27 | 0.34 | 1.00 | 0.26 | 0.48 | 0.36 | 0.38 | 1.00 | 0.30 | 0.56 |
| Pearson FC (GSR) | 0.14 | 0.12 | 0.26 | 1.00 | 0.23 | 0.22 | 0.14 | 0.30 | 1.00 | 0.26 |
| Partial FC (GSR) | 0.15 | 0.15 | 0.48 | 0.23 | 1.00 | 0.23 | 0.21 | 0.56 | 0.26 | 1.00 |
| | GM_512 | | | | | Cort_512 | | | | |
| Structural | 1.00 | 0.28 | 0.29 | 0.15 | 0.18 | 1.00 | 0.31 | 0.36 | 0.22 | 0.23 |
| Pearson FC | 0.28 | 1.00 | 0.34 | 0.06 | 0.13 | 0.31 | 1.00 | 0.38 | 0.11 | 0.20 |
| Partial FC | 0.29 | 0.34 | 1.00 | 0.24 | 0.43 | 0.36 | 0.38 | 1.00 | 0.27 | 0.52 |
| Pearson FC (GSR) | 0.15 | 0.06 | 0.24 | 1.00 | 0.11 | 0.22 | 0.11 | 0.27 | 1.00 | 0.17 |
| Partial FC (GSR) | 0.18 | 0.13 | 0.43 | 0.11 | 1.00 | 0.23 | 0.20 | 0.52 | 0.17 | 1.00 |
| | GM_256 | | | | | Cort_256 | | | | |
| Structural | 1.00 | 0.31 | 0.33 | 0.17 | 0.19 | 1.00 | 0.35 | 0.41 | 0.24 | 0.25 |
| Pearson FC | 0.31 | 1.00 | 0.36 | 0.04 | 0.11 | 0.35 | 1.00 | 0.40 | 0.10 | 0.19 |
| Partial FC | 0.33 | 0.36 | 1.00 | 0.25 | 0.33 | 0.41 | 0.40 | 1.00 | 0.26 | 0.45 |
| Pearson FC (GSR) | 0.17 | 0.04 | 0.25 | 1.00 | 0.06 | 0.24 | 0.10 | 0.26 | 1.00 | 0.13 |
| Partial FC (GSR) | 0.19 | 0.11 | 0.33 | 0.06 | 1.00 | 0.25 | 0.19 | 0.45 | 0.13 | 1.00 |
| | GM_128 | | | | | Cort_128 | | | | |
| Structural | 1.00 | 0.35 | 0.38 | 0.22 | 0.31 | 1.00 | 0.37 | 0.47 | 0.28 | 0.40 |
| Pearson FC | 0.35 | 1.00 | 0.37 | 0.04 | 0.25 | 0.37 | 1.00 | 0.39 | 0.10 | 0.31 |
| Partial FC | 0.38 | 0.37 | 1.00 | 0.25 | 0.60 | 0.47 | 0.39 | 1.00 | 0.26 | 0.71 |
| Pearson FC (GSR) | 0.22 | 0.04 | 0.25 | 1.00 | 0.15 | 0.28 | 0.10 | 0.26 | 1.00 | 0.22 |
| Partial FC (GSR) | 0.31 | 0.25 | 0.60 | 0.15 | 1.00 | 0.40 | 0.31 | 0.71 | 0.22 | 1.00 |

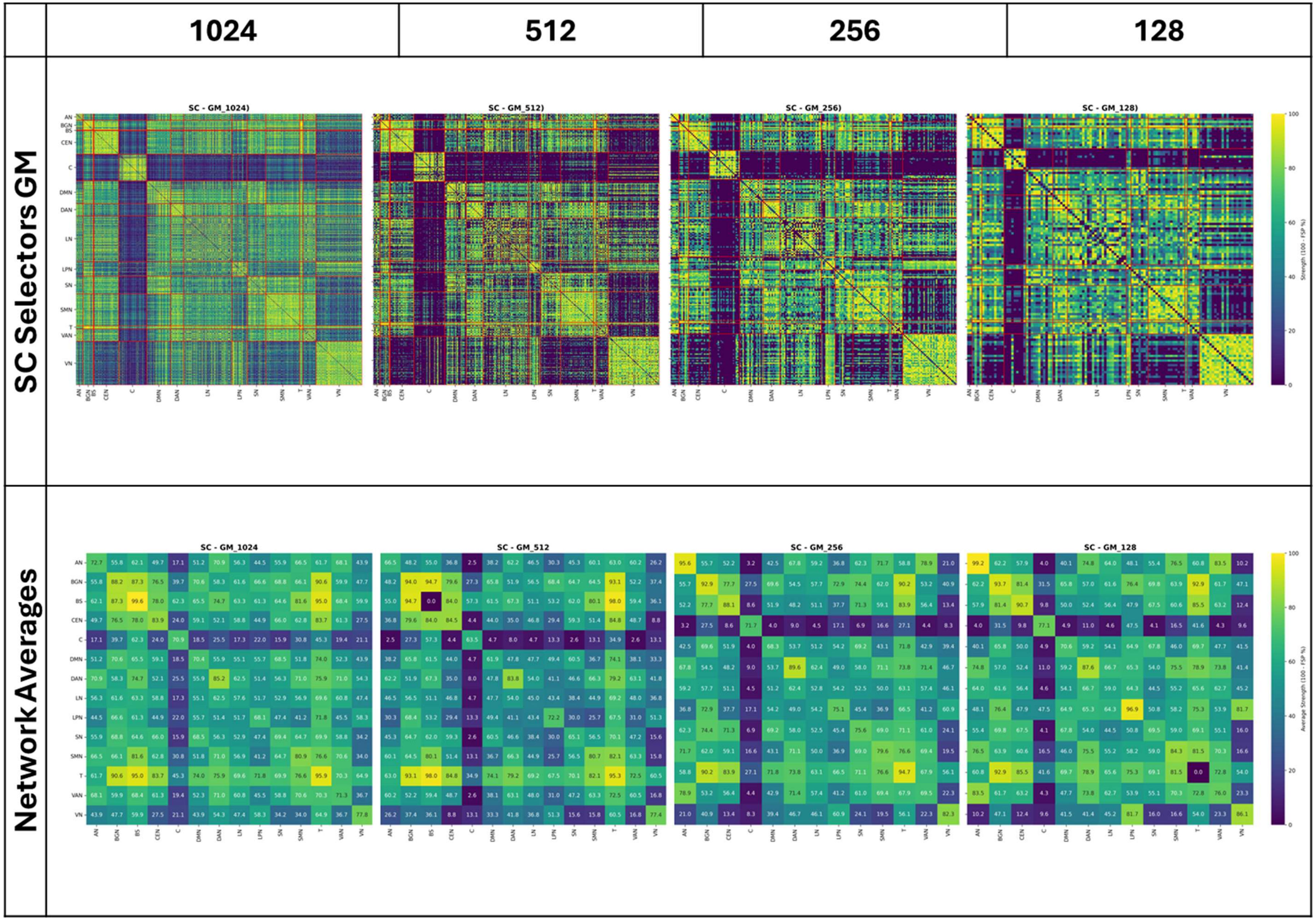


*Figure S 2: Structural selector matrices (SC) (top) and network averages (bottom) for the four gray matter parcellations. Note that the two finer atlases have two brain stem (BS) regions.*

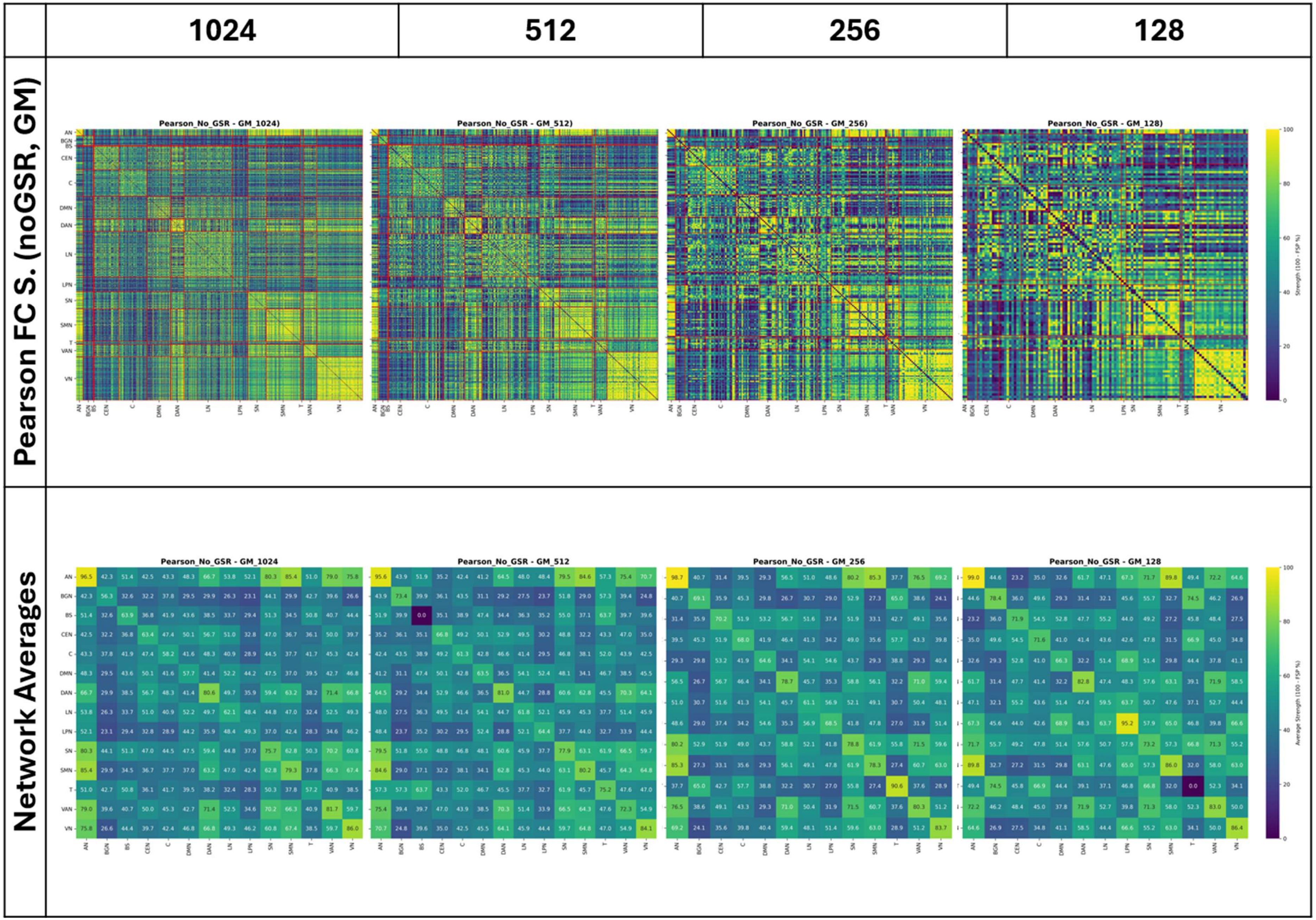



*Figure S 3: FC-based selector matrices for Pearson correlation without GSR (top) and network averages (bottom) for the four gray matter parcellations. Note that the two finer atlases have two brain stem (BS) regions.*

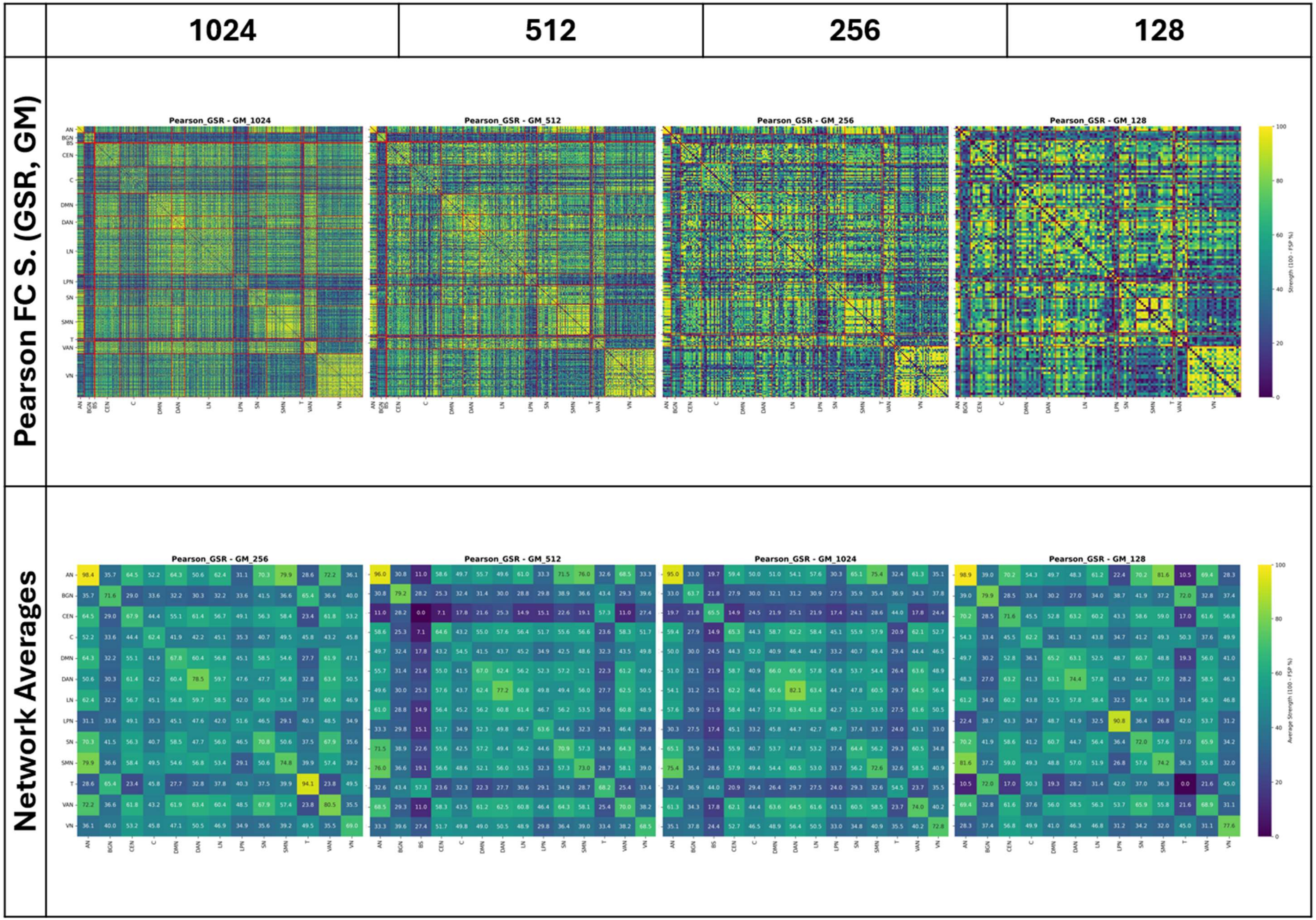



*Figure S 4: FC-based selector matrices for Pearson correlation with GSR (top) and network averages (bottom) for the four gray matter parcellations. Note that the two finer atlases have two brain stem (BS) regions.*

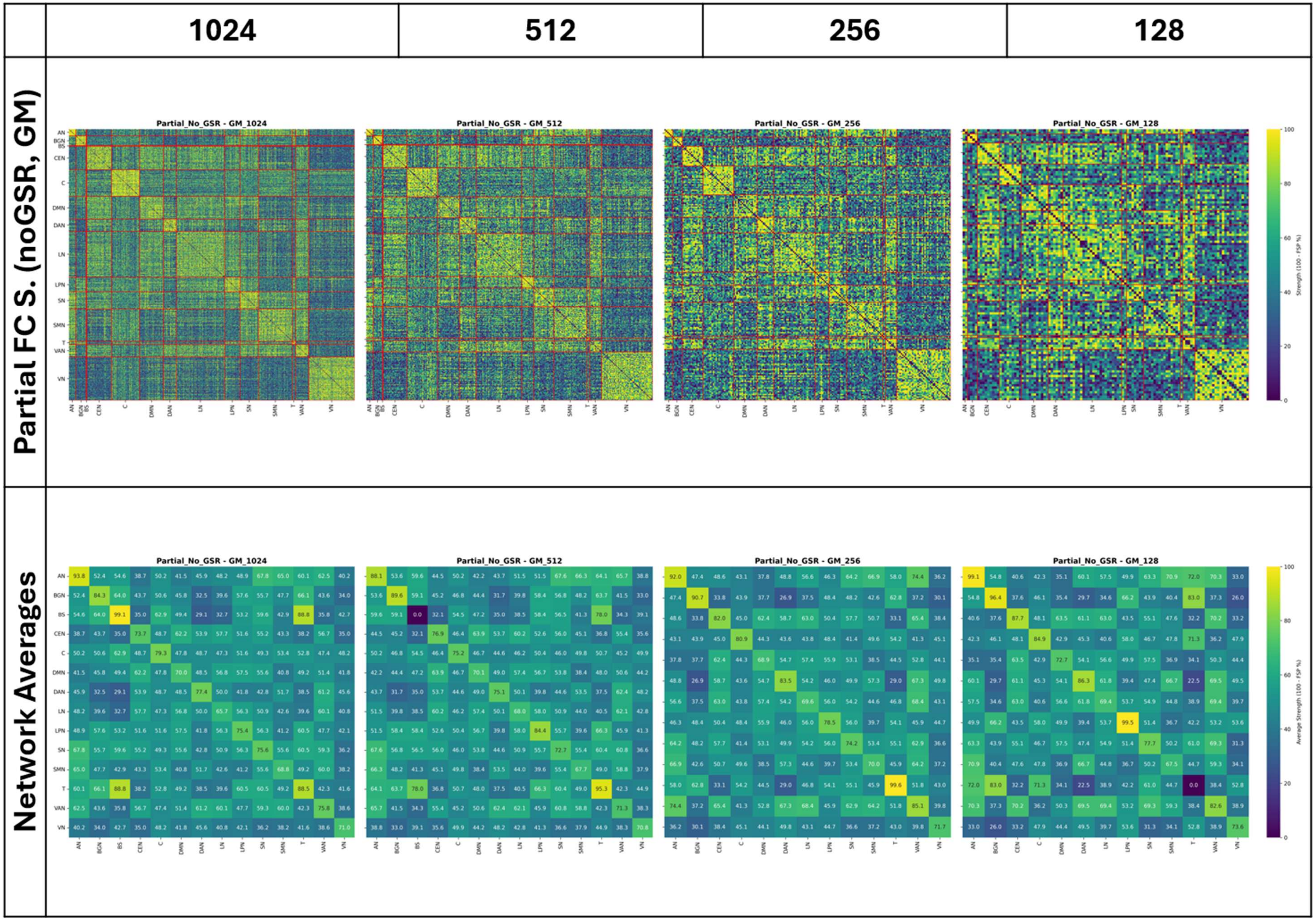


*Figure S 5: FC-based selector matrices for partial correlation without GSR (top) and network averages (bottom) for the four gray matter parcellations. Note that the two finer atlases have two brain stem (BS) regions.*

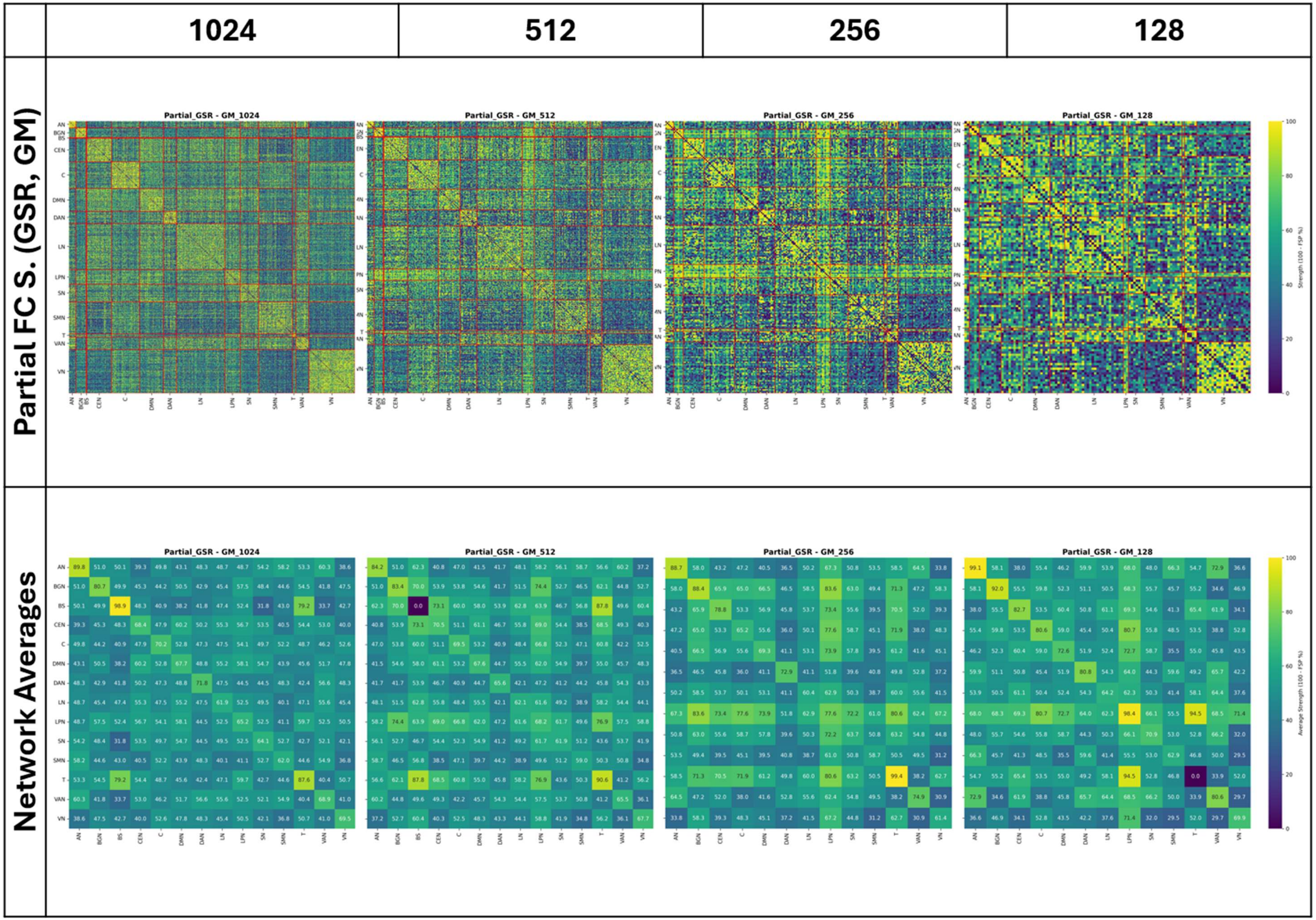


*Figure S 6: FC-based selector matrices for partial correlation with GSR (top) and network averages (bottom) for the four gray matter parcellations. Note that the two finer atlases have two brain stem (BS) regions.*

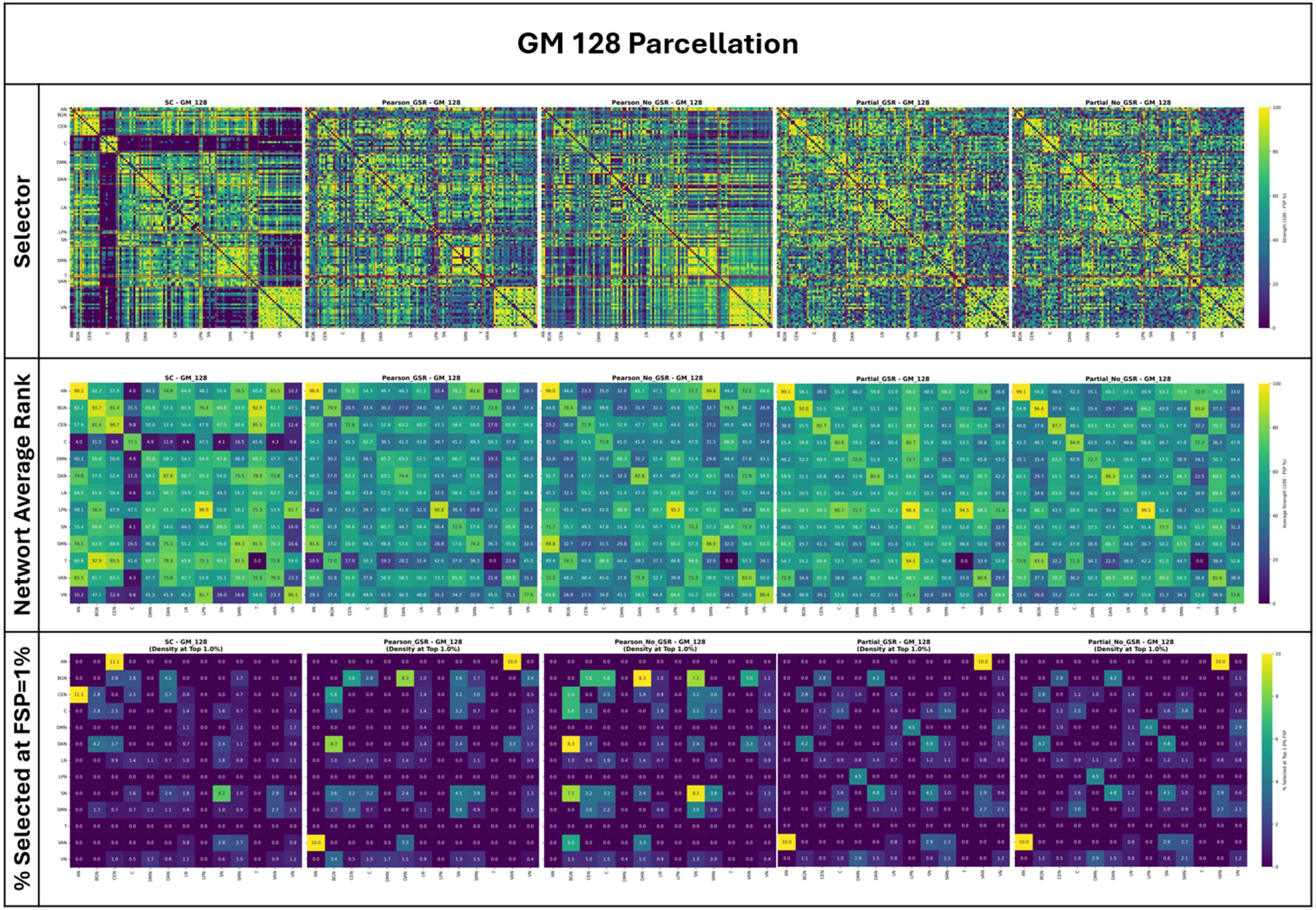


*Figure S 7: All selector matrices for the GM_128 parcellation (top), network averages (middle), and percent of selected edges at FSP = 1%.*

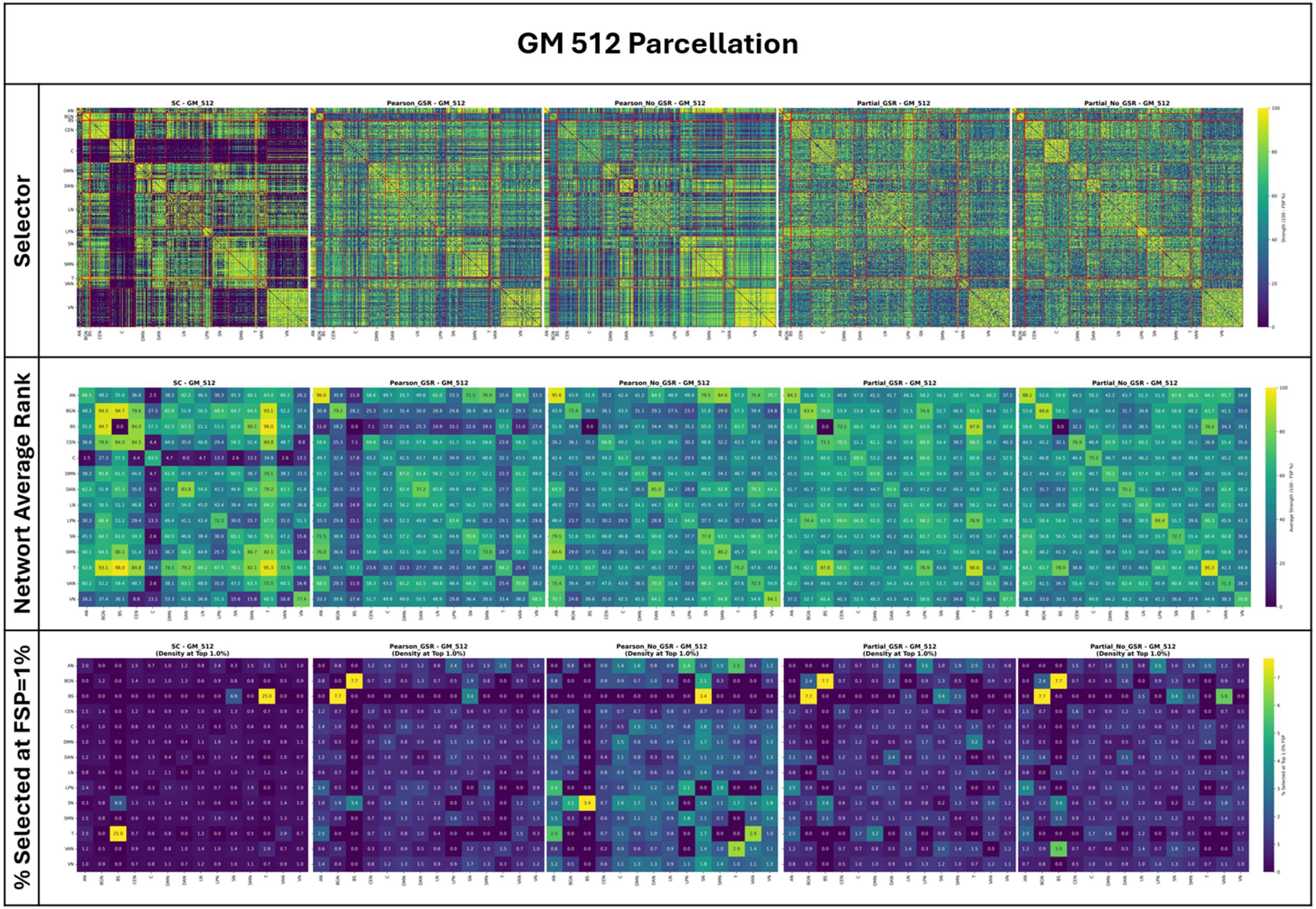


*Figure S 8: All selector matrices for the GM_512 parcellation (top), network averages (middle), and percent of selected edges at FSP = 1%.*

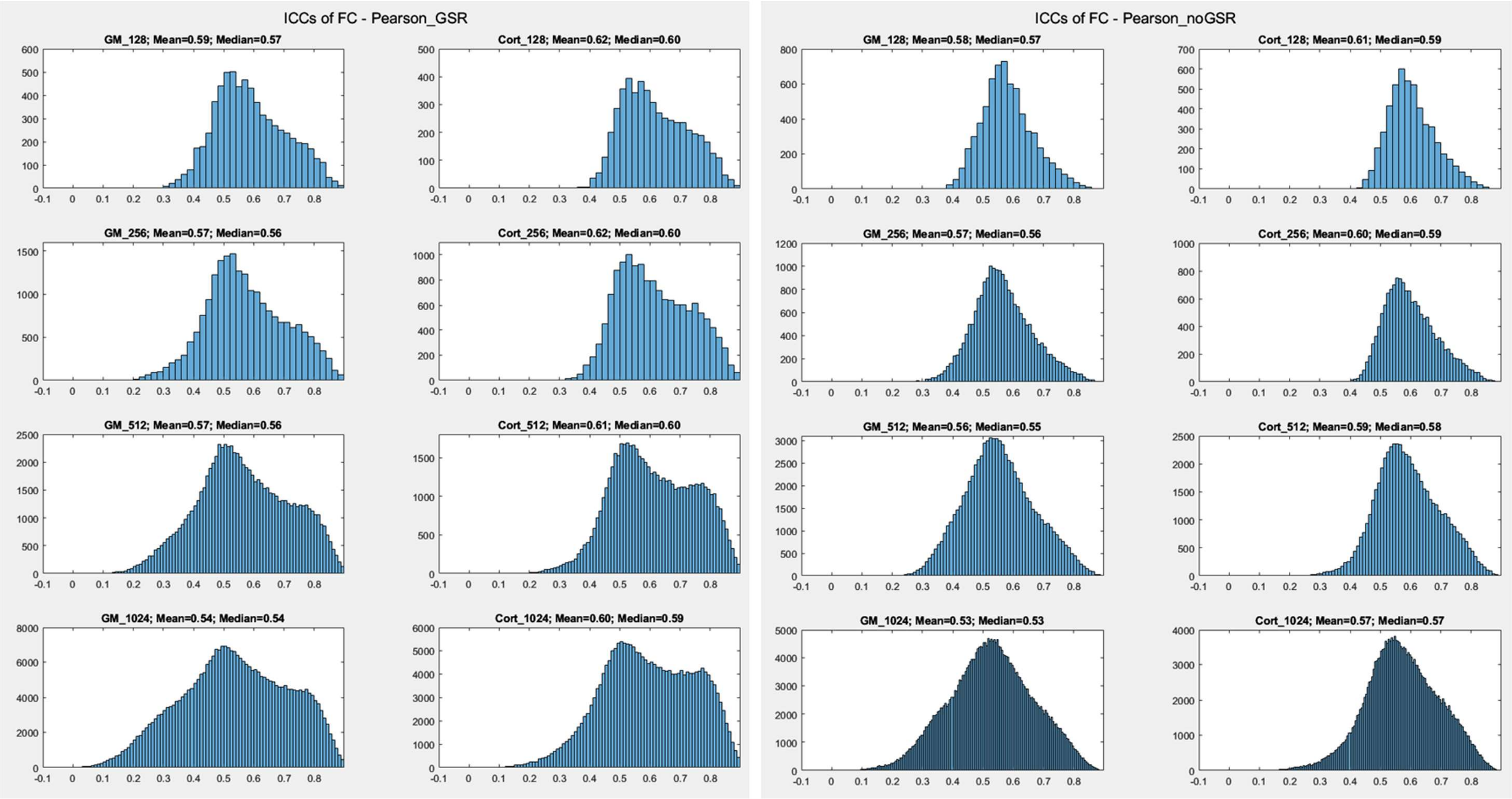


*Figure S 9: Histograms of reliability in terms of intra-class correlation (ICC) for individual connections for Pearson correlation (z-values) FC with (left) and without (right) global signal regression (GSR).*

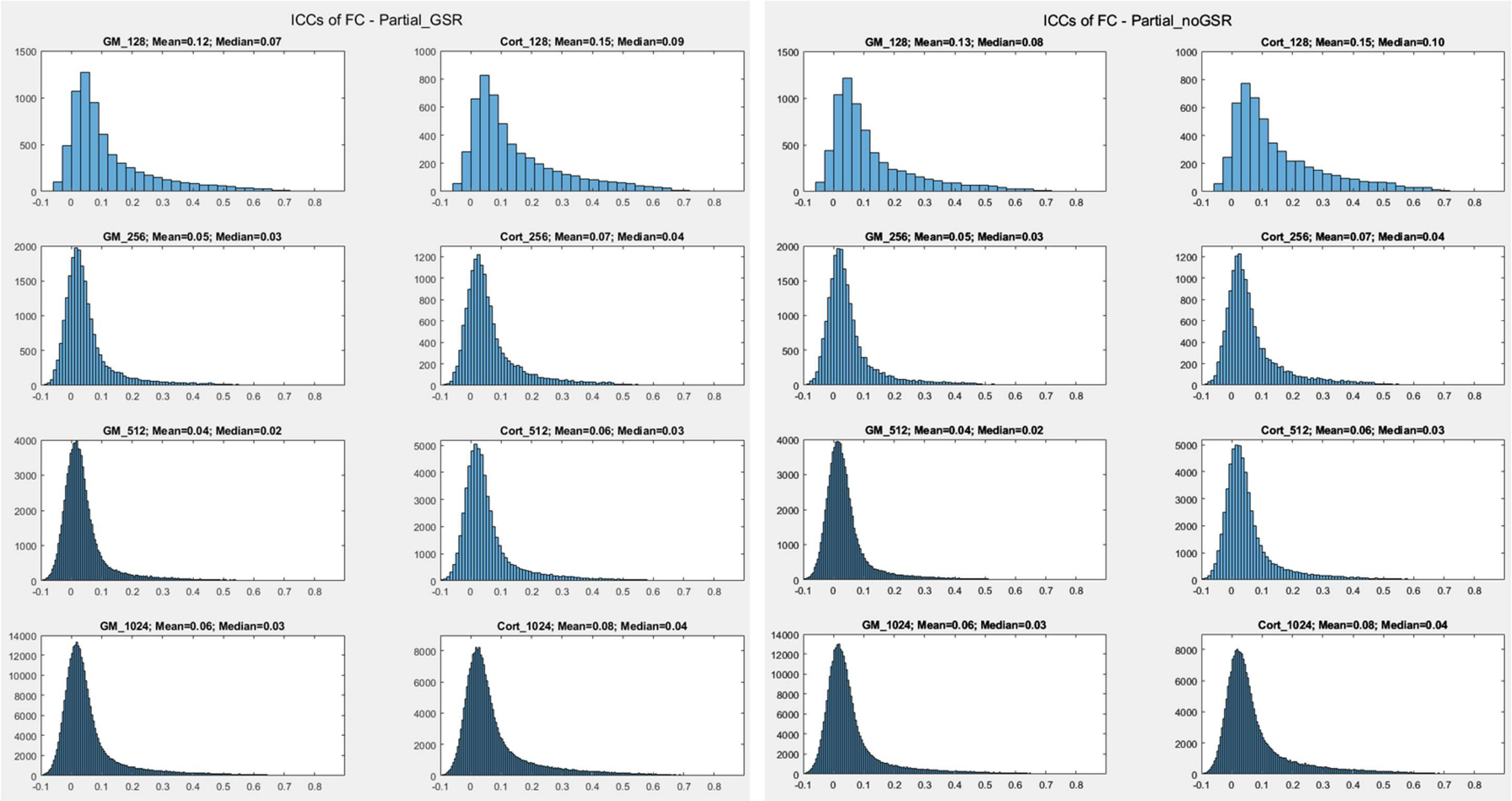


*Figure S 10: Histograms of reliability in terms of intra-class correlation (ICC) for individual connections for partial correlation (z-values) FC with (left) and without (right) global signal regression (GSR).*

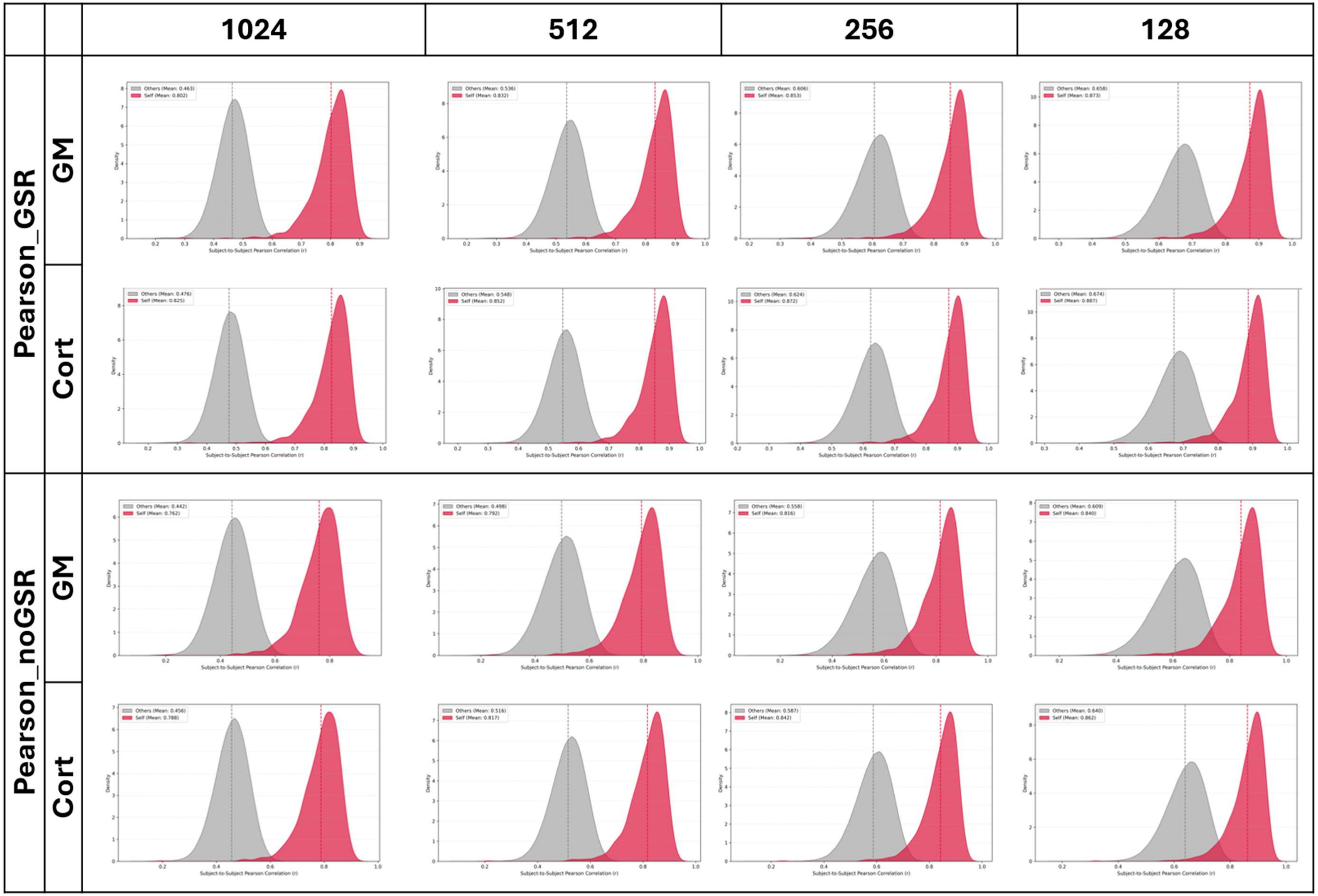


*Figure S 11: Histograms of similarity measure, i.e. Pearson correlation, between sessions for the same subject in red and for different people in grey for Pearson correlation (z-values) FC with (top) and without (bottom) global signal regression (GSR). Note that the overlap between these distributions does not represent mismatches, as the self-similarity of a person only has to be higher than the similarities of this person with any other person and not higher than all mismatched similarities.*

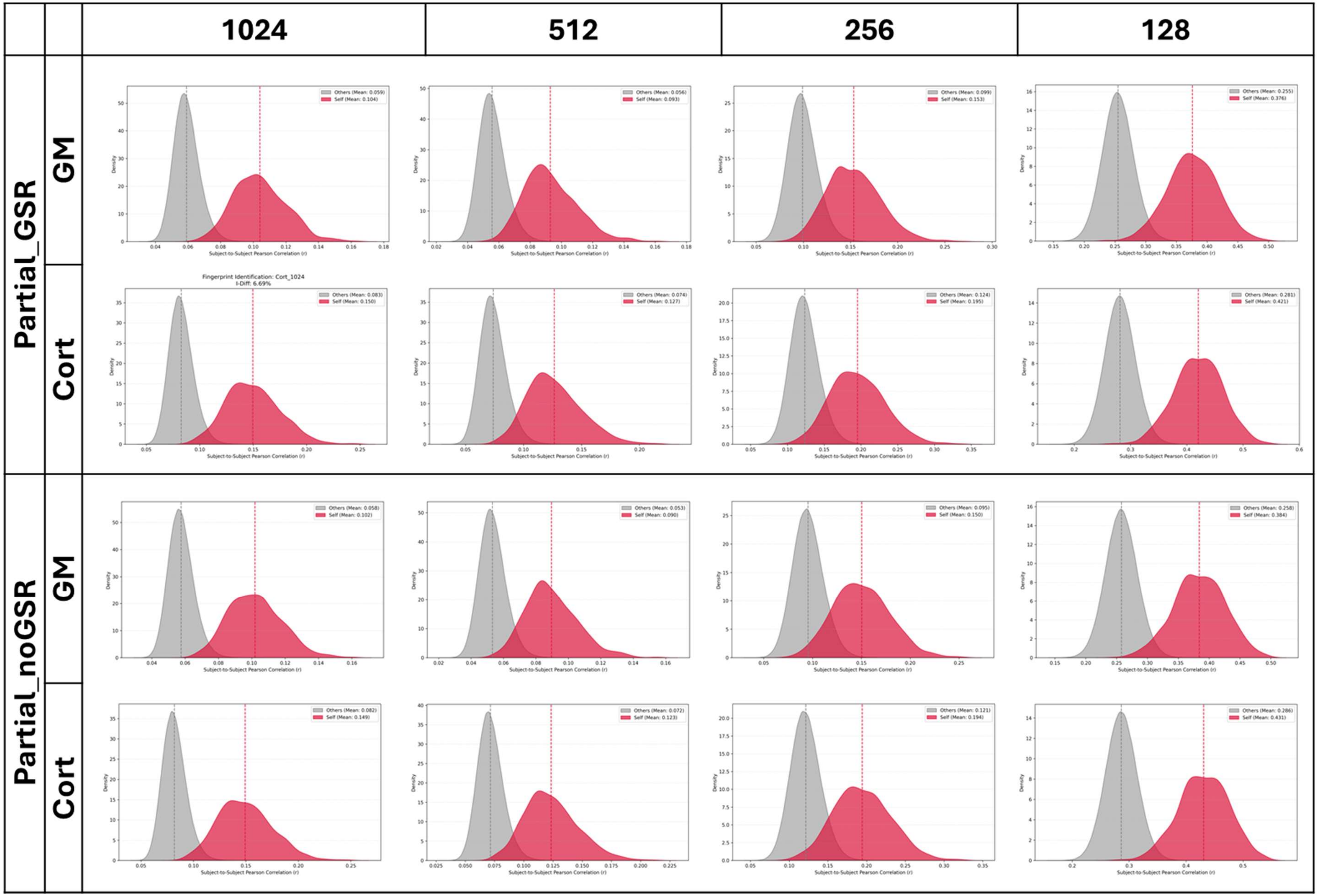


*Figure S 12: Histograms of similarity measure, i.e. Pearson correlation, between sessions for the same subject in red and for different people in grey for partial correlation (z-values) FC with (top) and without (bottom) global signal regression (GSR).*

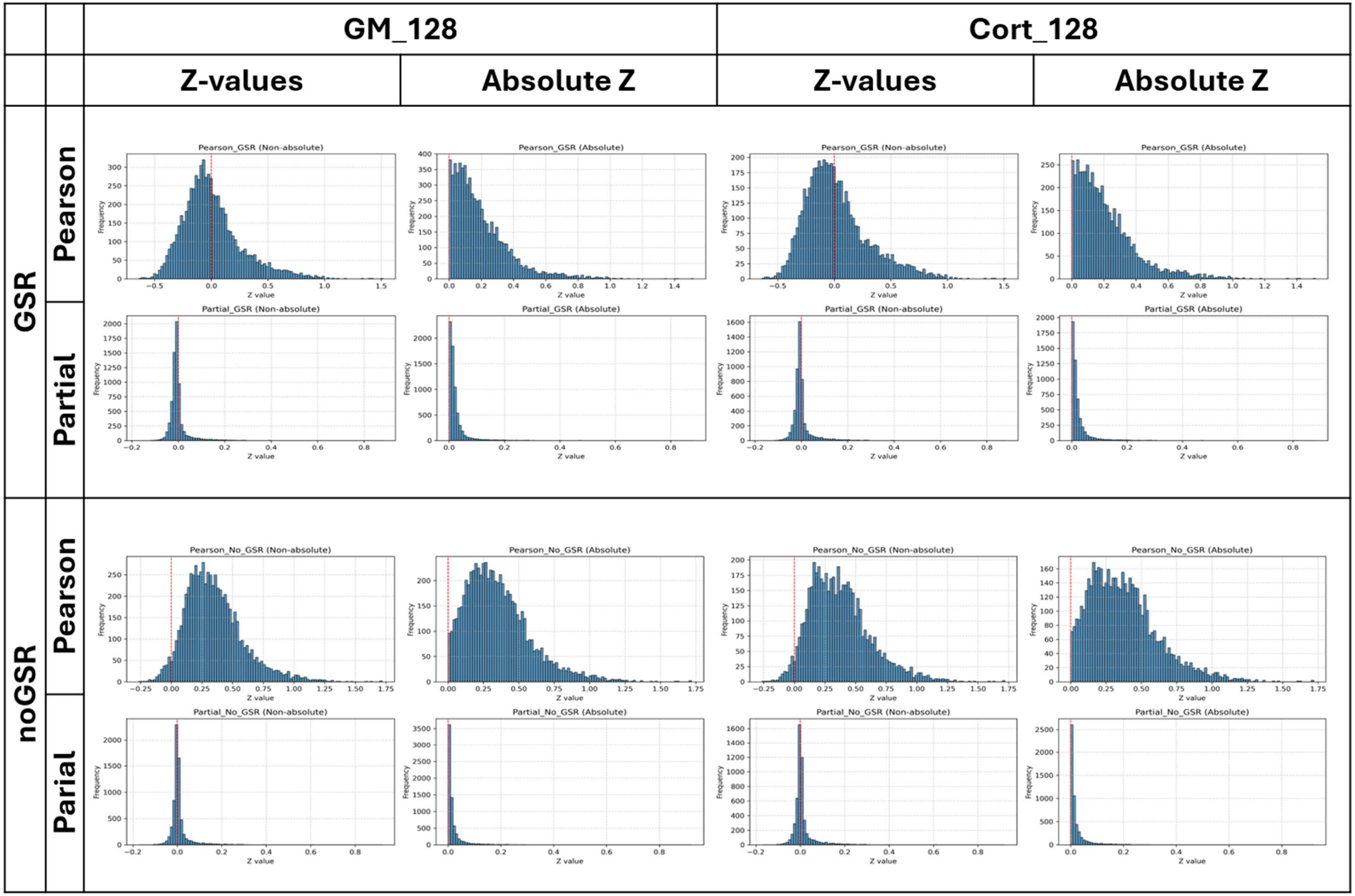



*Figure S 13: Histograms of FC z-values and absolute z-values of the FC-based selector matrices for the gray matter (GM) and cortical (Cort) 128-parcellations for partial and Pearson correlation with and without global signal regression (GSR).*

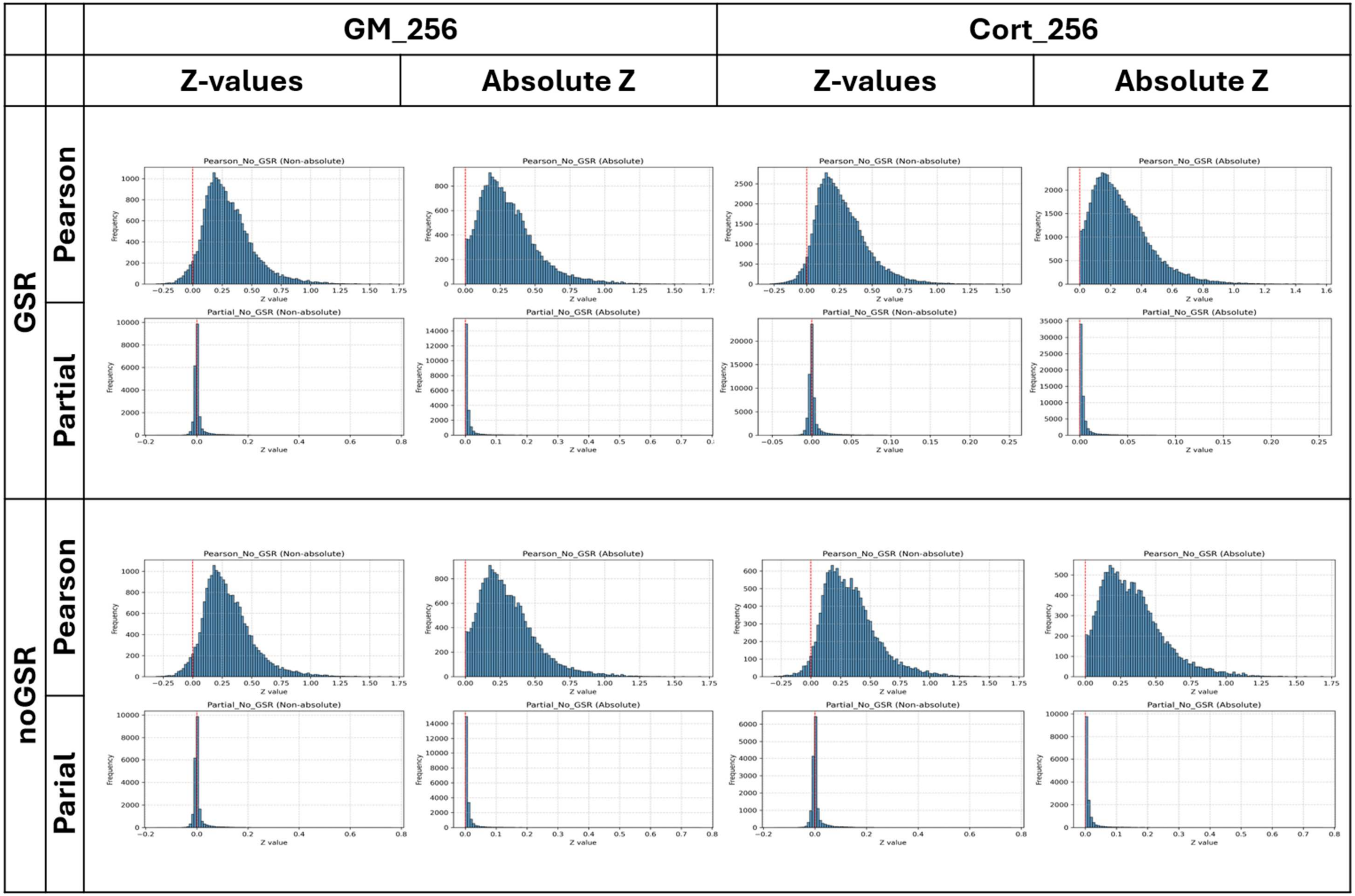



*Figure S 14: Histograms of FC z-values and absolute z-values of the FC-based selector matrices for the gray matter (GM) and cortical (Cort) 256-parcellations for partial and Pearson correlation with and without global signal regression (GSR).*

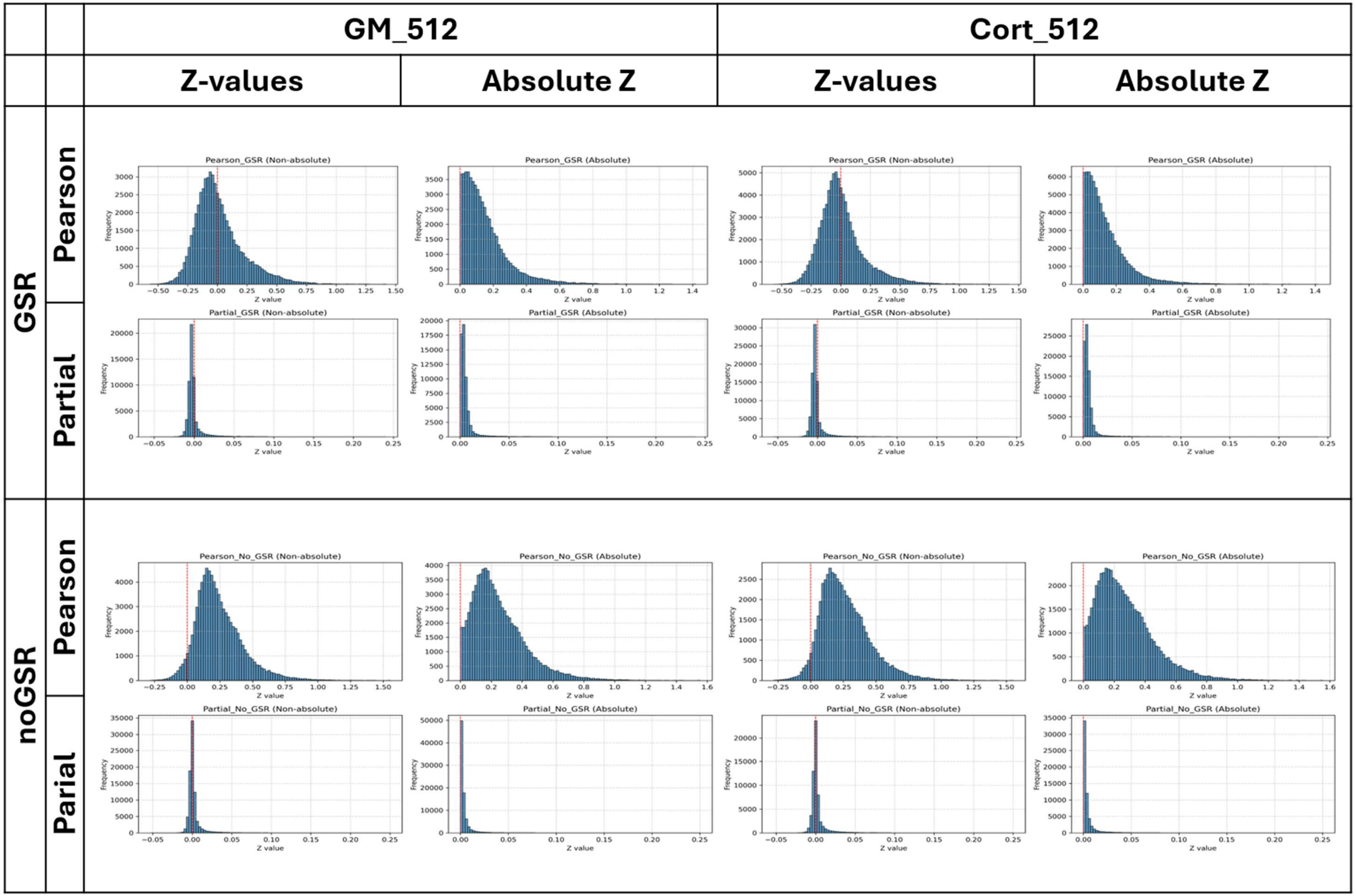



*Figure S 15: Histograms of FC z-values and absolute z-values of the FC-based selector matrices for the gray matter (GM) and cortical (Cort) 512-parcellations for partial and Pearson correlation with and without global signal regression (GSR).*

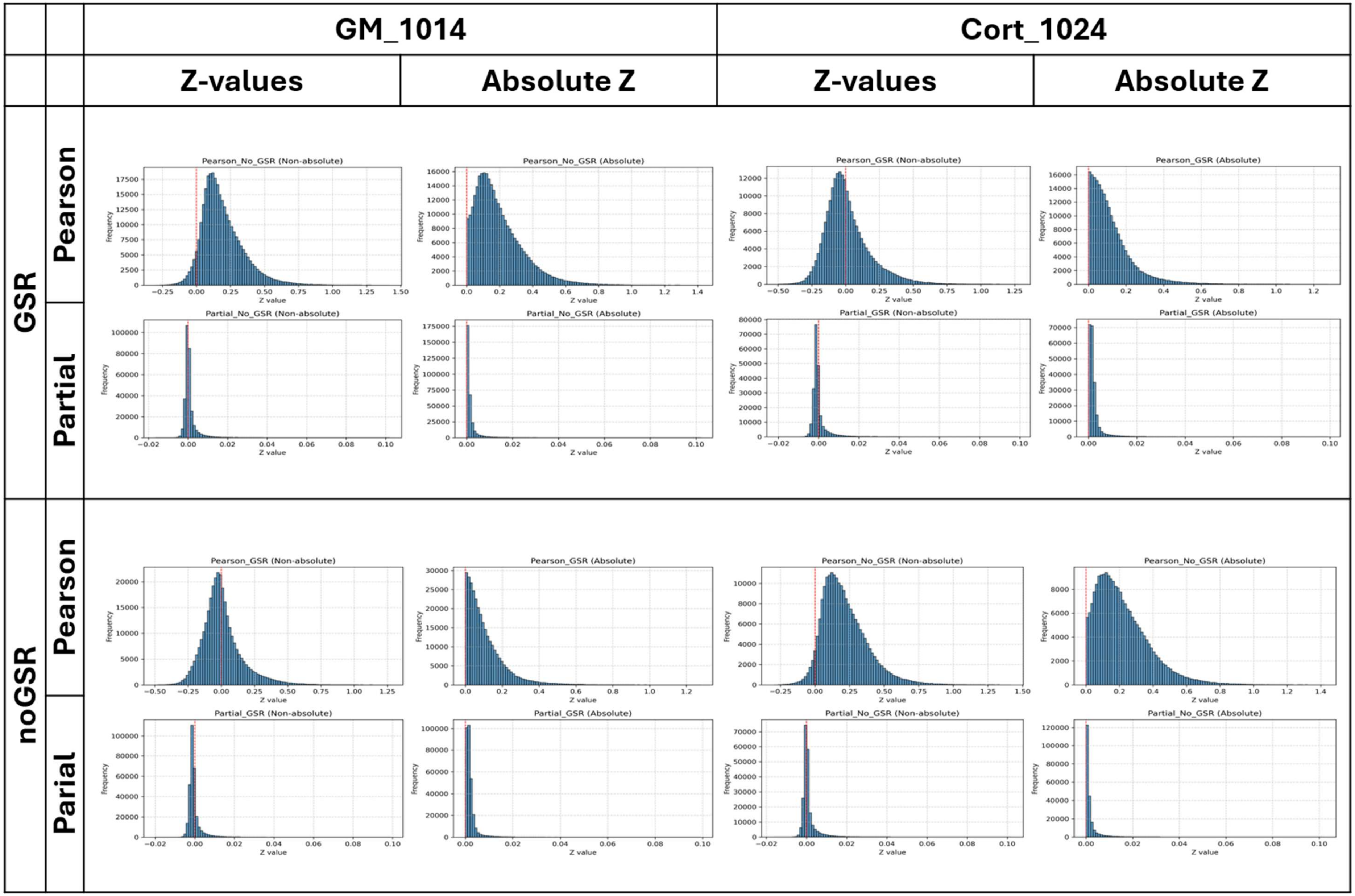


*Figure S 16: Histograms of FC z-values and absolute z-values of the FC-based selector matrices for the gray matter (GM) and cortical (Cort) 1024-parcellations for partial and Pearson correlation with and without global signal regression (GSR).*
